# Towards a mechanism of cyclic AMP-dependent waveform switching in a motile flagellum

**DOI:** 10.64898/2026.12.18.775097

**Authors:** Sophia Fochler, Gabriel Crossfield, Benjamin J Walker, Richard J Wheeler, Eva Gluenz

**Affiliations:** Institute of Cell Biology, University or Bern, Switzerland; Sir William Dunn School of Pathology, University of Oxford, Oxford, UK; Sir Graeme Davies Building, University of Glasgow, Scotland; Department of Mathematics, University College London, London, UK; Department of Mathematical Sciences, University of Bath, Bath, UK; Institute for Immunology and Infection Research, School of Biological Sciences, University of Edinburgh, Ashworth Laboratories, Edinburgh, UK; Medawar Building for Pathogen Research, Nuffield Department of Medicine, University of Oxford, Oxford, UK; Centre for Microbial Communities, Department of Chemistry and Bioscience, Aalborg University, Aalborg, Denmark

## Abstract

The mechanisms by which the second messenger cyclic adenine monophosphate (cAMP) elicits changes in the coordinated activity of dynein motor proteins and waveforms of motile cilia remain poorly understood. Waveform-switching in trypanosomatids is promoted by elevated levels of cAMP and requires a specific sub-set of inner dynein arms (IDAs). To identify signal transduction proteins upstream of the IDAs we conducted here a systematic gene deletion and protein tagging screen of putative cAMP signal transduction proteins in *Leishmania mexicana*. The results confirmed that swim speed decreased upon removal of adenylate cyclases from the flagellar tip and increased upon removal of flagellar phosphodiesterases (PDEs). Cyclic AMP Response Protein 1 (CARP1) was identified as the transducer of the cAMP signal that leads to waveform switching: Mutagenesis of the predicted CARP1 cAMP binding site rendered cells blind to elevated cAMP levels and stabilised the symmetric waveform that supports forward swimming. Upon deletion of CARP1, the cells remained blind to elevated cAMP levels but lost their preference for symmetric waveforms. In the presence of wild-type CARP1, elevated cAMP levels resulted in waveform switching and cell rotation, with no detrimental effect on cell growth. By contrast, increasing the cAMP concentration in *Trypanosoma brucei* bloodstream forms by pharmacological inhibition or RNAi knockdown of PDEs caused persistent backwards swimming prior to cytokinesis failure and cell death. Trypanosomes with reduced CARP1 did not swim backwards and remained viable. These results show that CARP1 functions as a transducer of a cAMP signal that promotes flagellar waveform switching and suggest that persistent backwards swimming is lethal for bloodstream form trypanosomes.

## Introduction

Motile cilia (also called flagella) are ancient evolutionarily conserved organelles, essential for a plethora of biological functions from the movement of unicellular eukaryotes (Beneke et al., 2019; Ginger et al., 2008; Shimogawa et al., 2018; Wan and Jekely, 2021) to reproduction (Wloga et al., 2024), embryo development (Amack, 2022) and vertebrate organ function (Wallmeier et al., 2020). The fundamental mechanism of how flagellar bending is achieved through dynein motors driving the shear sliding of adjacent microtubule doublets has been known for many decades (Brokaw, 1965; Satir, 1968; Satir et al., 2014). Studies across diverse species identified the second messengers, calcium (Ca^2+^) and cyclic-adenosine monophosphate (cAMP), as common modulators of waveform shape and type (Brokaw, 1979; Brokaw, 1987; Edwards et al., 2018; King and Patel-King, 1995; Kinukawa et al., 2006; Mizuno et al., 2012; Mukhopadhyay and Dey, 2016; Shiba et al., 2008; Stival et al., 2018). However, how an axonemal structure made up of a conserved repeating 96-nm repeat structure can give rise to multiple waveforms and complex biological responses to environmental cues, and how second messenger signals are transduced to influence dynein dynamics, is poorly understood.

The genetic tractability of *Leishmania* and *Trypanosoma sp.* (obligatory parasites of the class Kinetoplastea) and their ability to switch between waveforms (Bargul et al., 2016; Gadelha et al., 2007; Heddergott et al., 2012; Walker et al., 2019; Walker and Wheeler, 2019; Wang et al., 2020) makes them powerful model organisms to interrogate the mechanisms that govern switching. A symmetric tip-to-base waveform is used for normal forward swimming; a switch to a base-to-tip waveform causes cell rotation (Bargul et al., 2016; Gadelha et al., 2006) and, if persistent, backwards swimming in *T. brucei* (Bargul et al., 2016; Heddergott et al., 2012). Demembrenated and ATP-reactivated *Leishmania* axonemes can beat and have a sensitivity to cAMP, which causes waveform switching (Mukhopadhyay and Dey, 2016). The motility phenotypes of cells that had lost any one of the eight axonemal dynein arms by gene deletion were recently reported for *L. mexicana*, identifying an important role for the single-headed inner dynein arm isoform d (IDAd) in executing base-to-tip beats (Fochler et al., 2025).

cAMP is produced from ATP by adenylate cyclases (ACs) and degraded to AMP by phosphodiesterases (PDEs) within cellular nanodomains (Bock et al., 2024). Kinetoplastids lack the G protein-coupled receptors that are the canonical activators of eukaryotic ACs; instead, they possess numerous transmembrane ACs with an extracellular putative receptor domain and an intracellular AC domain (Salmon, 2018). The flagellum harbours numerous AC and PDE isoenzymes (Oberholzer et al., 2011); their genetic or pharmacological perturbation alters the collective migratory behaviour of *T. brucei* procyclic forms in assays for ‘social motility’ *in vitro* (Oberholzer et al., 2015) and prevents colonisation of tsetse fly salivary glands (Bachmaier et al., 2022; Shaw et al., 2019). TbPDE-B1 and -B2 are the major determinants of intracellular cAMP levels in *T. brucei* bloodstream forms, and their combined depletion results in cytokinesis block failure and cell death (Oberholzer et al., 2007; Zoraghi and Seebeck, 2002).

How cAMP signals are transduced in kinetoplastids has remained a longstanding question. Divergence of trypanosomatid signalling pathways from model systems complicates the analysis: one of the main transducers of cAMP signals in many eukaryotes, Protein kinase A (PKA), has orthologs in kinetoplastids with a role in waveform modulation (Fochler et al., 2026). However, these do not bind cAMP and are instead regulated by nucleoside analogues (Bachmaier et al., 2019; Ober et al., 2024). Flagellum-localised cyclic AMP response proteins (CARPs) have been found to be downstream of a cAMP signal (Bachmaier et al., 2023; Gould et al., 2013) but their functions remain unknown.

Here, we sought to identify components of cAMP signal transduction pathways that modulate flagellar beating, by conducting a systematic analysis of the localisations and gene deletion phenotypes of 8 ACs, 7 PDEs and 18 putative cyclic nucleotide transducers in *Leishmania mexicana*. We found that CARP1 (LmxM.31.3970) is the sole transducer of a cAMP signal that causes waveform switching in *L. mexicana* and *T. brucei* bloodstream forms. In *L. mexicana* this switch causes cell rotation while the *T. brucei* bloodstream forms become locked in a persistent backward swimming state that precedes the cytokinesis block and subsequent lethality. We propose a model where a cAMP signal generated at the flagellum tip by receptor-type adenylyl cyclases modulates swim speed; the cAMP signal is then transduced via the radially asymmetrically positioned kinetoplastid-specifc CARP1 protein and converges at a sub-set of conserved inner dynein arm motor proteins in the 96-nm repeat structure of the motile flagellum to drive waveform-switching.

## Results

### Identification of putative cyclic nucleotide signalling proteins

Putative cyclic nucleotide signalling components were identified though iterative searches of TriTrypDB (Shanmugasundram et al., 2023) using protein domain searches (El-Gebali et al., 2019; Pandurangan et al., 2019; Paysan-Lafosse et al., 2023). Searches for adenylate cyclase proteins (AC; Pfam PF00211), associated with cAMP synthesis retrieved seven previously known AC proteins. A protein BLAST (Altschul et al., 1990) search against the *L. mexicana* predicted proteome, using RAC-a2 (LmxM.17.0200) as a query, identified one additional protein containing a nucleotide cyclase domain (hypothAC; SUPERFAMILY SSF55073), hypothAC (LmxM.05.0050, expectation value 2×10^-6^) (Figure 1A). RAC-a1, -a2, -b1, b2, RAC and RAC-a-like had a canonical receptor-type AC domain architecture, while sAC and hypothAC had no transmembrane domains (Fig. S1A). Searches for phosphodiesterases (PDE; Pfam PF00233) yielded seven proteins (Figure 1B, Fig. S1A) and searches for proteins containing putative cyclic nucleotide binding domains (CNBD; Pfam PF00027, SUPERFAMILY SSF51206) retrieved 13 proteins, each with 1-4 predicted CNBDs and varied sizes and domain architectures (Figure 1C, Fig. S1A). This included the previously named CARP1 and Flagellar Member 6 (FLAM6). The CNBD-containing regulatory subunits of protein kinase A (PKAR) were not included, as kinetoplastid PKARs do not bind cyclic nucleotides (Fochler et al., 2025; Ober et al., 2024). Also excluded were three DUF21 domain-containing proteins with CNBDs, since these were shown to function as dimerization rather than cyclic nucleotide binding domains in homologues of divalent metal cation transporters (CNNMs) (Chen et al., 2018). The remaining *Leishmania* CNBD containing proteins, for which the cAMP binding activity of the CNBD is untested, were named <u>p</u>utative (cyclic) <u>nu</u>cleotide/<u>nu</u>cleoside transducers (PNUT). Of the CARP proteins (Gould et al., 2013), only CARP1 has a CNBD. In the last step we added to the list the *L. mexicana* syntenic ortholog (LmxM.09.0780) of CARP2 (Tb927.11.12860), three non-syntenic orthologues (LmxM.30.0960, LmxM.30.0950 and LmxM.30.0930) of CARP3 (Tb927.7.5340), and a syntenic ortholog (LmxM.25.1460; RIB72B) of CARP4 (Tb927.3.1060).

**Figure 1.**
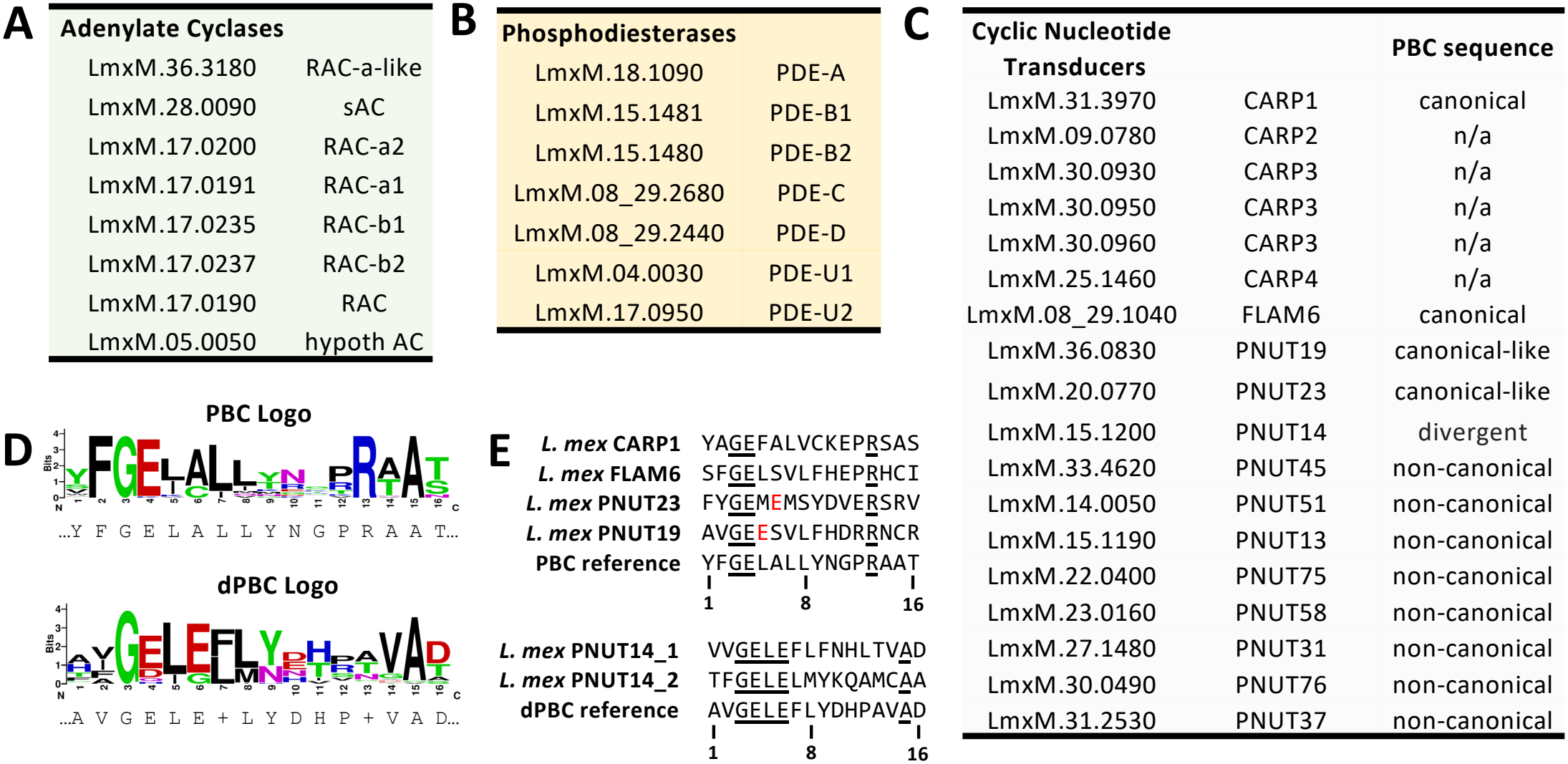
Identification of putative cyclic nucleotide signalling components. List of gene IDs and given names for putative cyclic nucleotide signalling components; **(A)** adenylate cyclases (AC), **(B)** phosphodiesterases (PDE) and **(C)** transducers (<u>p</u>utative cyclic <u>nu</u>cleotide/nucleoside transducers, PNUTs) encoded in the *L. mexicana* genome. The presence and categorisation of phosphate binding cassette (PBC) sequences is indicated. Not applicable (n/a) denotes proteins not predicted to contain CNBDs. **(D)** Consensus sequence logos (created by WebLogo (Crooks et al., 2004)) derived from reference panels of canonical PBC sequences (top) and divergent PBC (dPBC, bottom) sequences. **(E)** Alignment of *L. mexicana* sequences matching the canonical (top) or divergent (bottom) PBC reference sequences. Underlined residues indicate the conserved diagnostic residues on which we base our categorisation. Red colouring indicates glutamate residues (E) that may prevent cAMP binding (Bachmaier et al., 2019; Ober et al., 2024) (see Methods for the definition of PBC categories);

Distinctly positioned glycine, glutamate and arginine residues within the phosphate binding cassette (PBC) in the CNBD are indicative of cyclic nucleotide ligand binding; these are missing in PBCs where a cAMP to purine nucleoside ligand switch has occurred (Bachmaier et al., 2019; Ober et al., 2024). We used this information to examine the PBC sequences and identify likely cAMP transducers from within CARP1, FLAM6 and the PNUTs (Figure 1D, E). Canonical PBCs were only found in FLAM6 and CARP1. PNUT19 and PNUT23 each had a PBC that was categorized as canonical-like, owing to the presence of a second glutamate predicted to hinder cAMP binding (Fig. S1B, see Methods). Interestingly, the two CNBDs in PNUT14 closely resembled the dPBC reference (Figure 1D-E), suggesting they may bind similar ligands as PKAR. The PBC sequences in the remaining CNBDs lacked the conserved glycine, glutamate or arginine residues characteristic of canonical cAMP-binding CNBDs (Fig. S1B).

### Screening cyclic nucleotide signalling proteins for regulators of motility

A role for cAMP in modulating flagellar movement was reported for diverse species (Ayoub et al., 2025; Kendall et al., 2026; Kinukawa et al., 2006; Mukhopadhyay and Dey, 2016). We expect that proteins relevant to flagellar motility control would localize to specific flagellar domains and that deletion mutants would exhibit altered swimming behaviour. Therefore, we first used CRISPR-Cas9 to endogenously tag each AC, PDE, CARP and PNUT protein with mNG for localisation studies. Thirty components were successfully tagged on at least one of the termini (Figure S2).

Live-cell imaging of *Leishmania* identified at least nine distinct subcellular localisations where the fluorescent fusion proteins were located: distal flagellar enriched, whole flagellum enriched, proximal flagellum, collar and pocket, putative contractile vacuole complex (CVC), lysosome, nucleus, cell body puncta and a reticulated cell body signal (Figure 2A and Figure S2). Of the AC repertoire, C-terminally tagged RAC-a1 and RAC-a2 were enriched in the distal flagellum, with low signal in the cell body (Figure 2B and S2A). RAC and RAC-b1 were also enriched in the distal flagellum, with a stronger reticulated cell body signal that could be an artefact of expressing a tagged membrane protein (Fig. S2A). C-terminally tagged sAC was enriched in the whole flagellum, while N-terminally tagged sAC was seen throughout the cell. For flagellar-localised PDEs, C-terminally tagged PDE-A, -B1, -B2 and -D were all enriched in the distal flagellum (Figure 2B) consistent with results by Fort et al. (Fort et al., 2025). CARP1 and PNUT51 localised along the flagellum (Figures 2C, 2D and S2C). N-terminally tagged CARP1 also showed cell body signal, and an additional signal was seen for PNUT51 in the nucleus during cell division (Figure S2D). mNG::PNUT19 localised to the flagellar pocket and collar, with frequent localisation to the flagellar tip during cell division. C-terminally tagged PNUT19::mNG localised to the flagellar pocket collar only (Figures 2E, Figure S2E).

**Figure 2.**
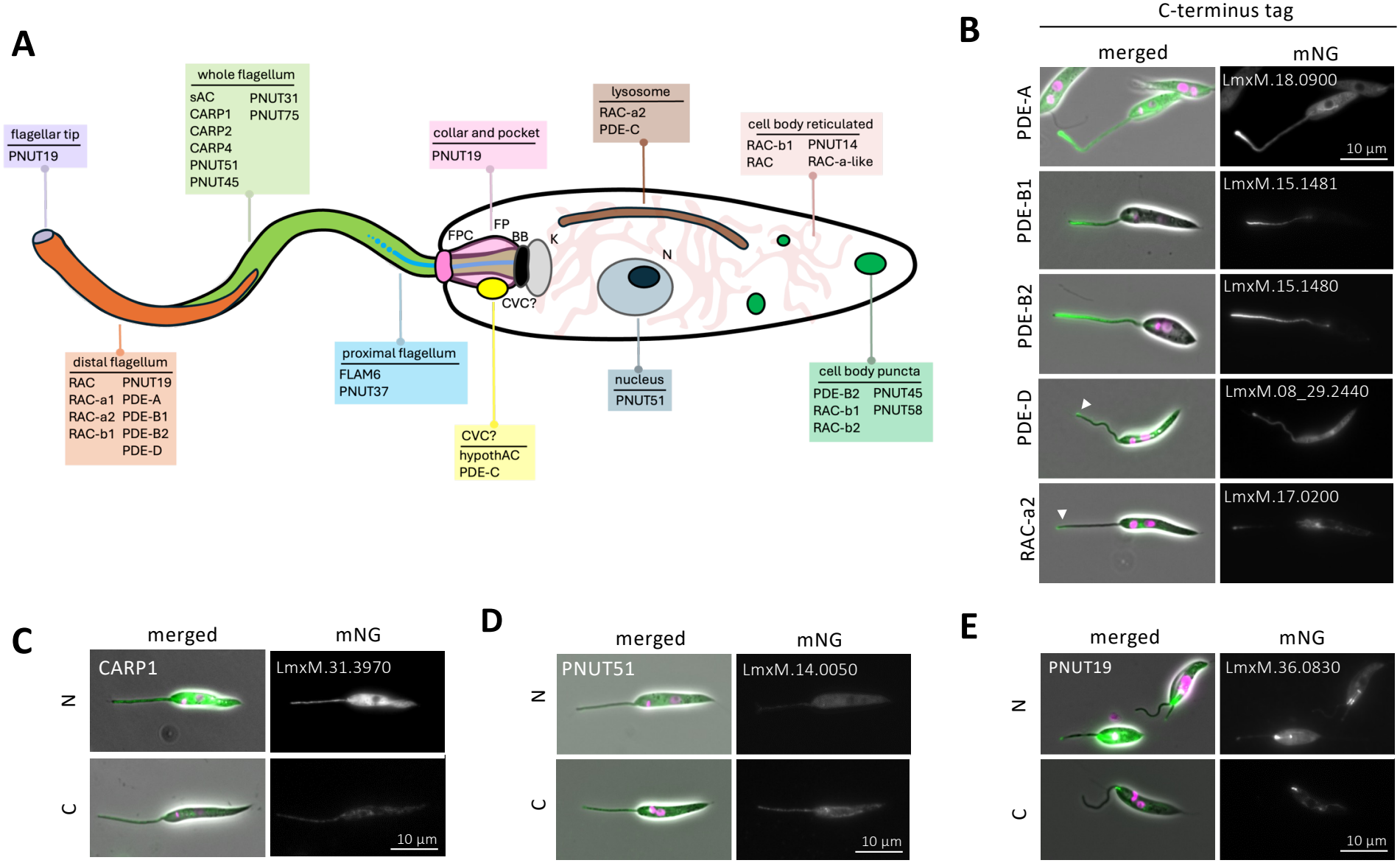
Subcellular localisations of putative cyclic nucleotide signalling components. **(A)** Cartoon showing the ten sub-cellular localisations where mNeonGreen (mNG) tagged proteins were observed in *L. mexicana* promastigotes. Micrographs can be found in Figure S2 and localisation descriptors summarised in Supplementary Table 1. Abbreviations; FPC, flagellar pocket collar. FP, flagellar pocket. BB, basal body. K, kinetoplast. CVC, contractile vacuole complex. **(B)** Micrographs showing localisation of C-terminally tagged PDE-A, PDE-B1, PDE-B2, PDE-D and RAC-a2 in the distal flagellum. White arrows mark the flagellum tip. Panels of micrographs showing the localisations of N- and C-terminally tagged **(C)** CARP1, **(D)** PNUT51, **(E)** PNUT19. The left columns show merged images (phase contrast, DNA fluorescence (magenta), mNG fluorescence (green)); the columns on the right show the mNG signal alone in greyscale.

Next we generated gene deletion mutants, using CRISPR-Cas9 (Beneke et al., 2017). We obtained 21 populations where the target gene was undetectable by PCR, and 2 populations where the target gene was still detectable (Figure S3), for which the motility was assessed by measuring swim speed and directionality (Beneke et al.) (Wheeler, 2017) (Figure 3A, Supplementary Table 1). Δ*PDE-A, -B1, -B2,* and *-D* presented increased swimming speeds, consistent with previous measurements (Beneke et al., 2019). Exploring whether faster swimming is phenotypically additive, we generated Δ*PDE-A* Δ*PDE-D*, and Δ*PDE-B1* Δ*PDE-B2* double deletion mutants (Figure S3). The double deletion mutants swam no faster than the respective single-gene deletion mutants (Figure 3B, C). Decreased swim speeds were seen for the Δ*RAC-a2* population. Reasoning that a deficiency of local cAMP production could be compensated by the removal of cAMP degraders, we tested whether subsequent deletion of *PDE-A*, *-B2* or *-D* could rescue the slower motility of Δ*RAC-a2*. Deletion of *PDE-A* or *PDE-D* in the Δ*RAC-a2* mutant, restored the swimming speed defect to that of the parental control; deletion of *PDE-B2* did not restore the swim speed (Figure 3D). Thus, under normal culture conditions, the cAMP levels within the flagellum that impact on swim speed appear to be dominantly defined by the balance of RAC-a2 against PDE-A and -D activity. For loss of CNBD containing proteins, Δ*CARP1,* Δ*PNUT51* and Δ*PNUT14* had the lowest population speed and directionality (Figure 3A), comparable to Δ*RAC-a2*.

**Figure 3.**
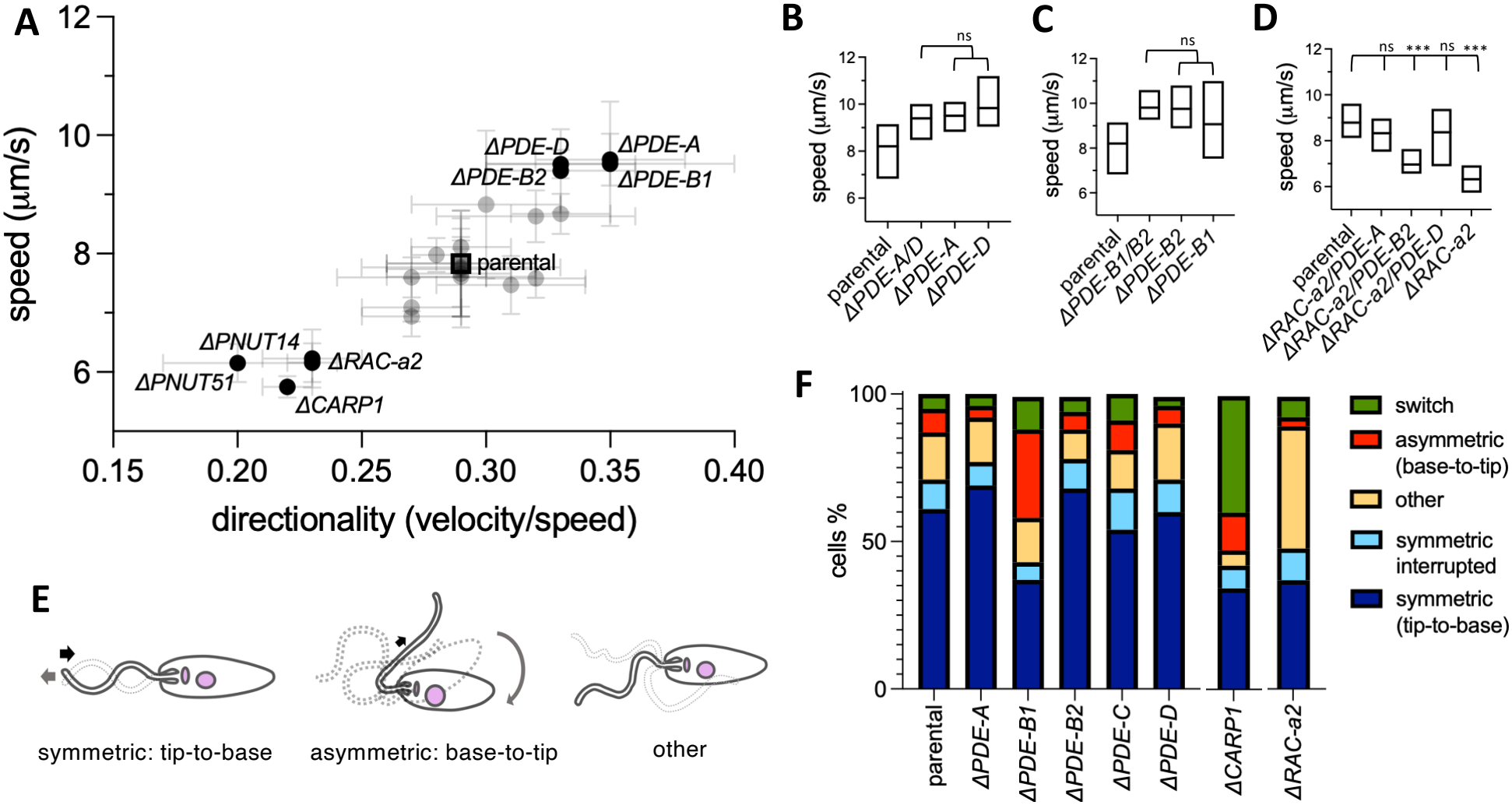
Motility analysis of gene deletion mutants. **(A)** Measurement of swim speed and directionality. Statistical significance was determined using unpaired Student’s t-test assuming equal variance. Black data points, P-values <0.05. Speed measurements from dual gene deletions alongside the corresponding single gene deletions **(B)** Δ*PDE-A/D,* **(C)** Δ*PDE-B1/B2* **(D)** Δ*RAC-a2 /PDE-A,* Δ*RAC-a2 /PDE-B2,* Δ*RAC-a2 /PDE-D*. Statistical significance was determined using unpaired Student’s t-test assuming equal variance. ns = not significant, p-value boundaries: * <0.05, ** <0.005, ***<0.001. Data points represent the average of at least three technical replicates, where a minimum of 2000 cells were tracked for each measurement. Error bars represent one standard deviation. **(E)** Cartoon depiction of symmetric tip-to-base, asymmetric base-to-tip and ‘other’ (neither symmetric tip-to-base nor asymmetric base-to-tip) waveform categories. Grey arrows indicate cell displacement direction; black arrows represent wave propagation direction; no arrows represents no distinct cell displacement or wave propagation direction. **(F)** Waveform instances, plotted as a percentage of cells in a population. A minimum of 80 cells were observed for each mutant. Dark blue, symmetric tip-to-base; Light blue, interrupted symmetric tip-to-base; red, asymmetric base-to-tip; green, switching between symmetric tip-to-base and asymmetric base-to-tip; orange, anything “other” that does not fall under the other categories.

*Leishmania* promastigotes use two main beat types for cell swimming: flagella of the parental cell line spend around two thirds of the time doing symmetric tip-to-base beats used for forward swimming and <10% of the time doing asymmetric base-to-tip beats, which result in cell rotation. The remaining time they are in other states, either undergoing aperiodic movements or remaining static (Figure 3E). Increased levels of cAMP promote switching from the tip-to-base beat to the base-to-tip beat (Mukhopadhyay and Dey, 2016). We assessed the prevalence of each beat type for AC or PDE mutants that showed altered speed in the motility assay (Figure 3A) and Δ*CARP1*, which harboured canonical or canonical-like PBC sequences and showed altered swim speeds. Δ*PDE-A*, Δ*PDE-D*, Δ*PDE-B2* behaved similar to parental controls. Δ*PDE-B1* and Δ*RAC-a2* less frequently underwent symmetric tip-to-base beats (<50%). While the remainder of the Δ*RAC-a2* cells were in the category ‘other’, Δ*CARP1* and Δ*PDE-B1* exhibited striking increases of asymmetric base-to-tip beat prevalence and switching between beat types (>40%) (Figure 3F). This identifies PDE-B1 as a likely key modulator of cAMP levels influencing the switch between beat types and CARP1 as likely an important transducer of that signal.

### CARP1 is required for the waveform switching response at elevated cAMP levels

Pharmacological inhibition of *Leishmania* PDEs using Compound B (CpdB, hereon called PDEi) (Gould et al., 2013) has previously been used as an effective *in vitro* tool for changing cAMP levels in cells and promote waveform switching (Fochler et al., 2025). We used PDEi alongside targeted mutagenesis to further probe the function of CARP1. As previously described, treatment with PDEi dramatically reduced prevalence of tip-to-base symmetric beat in the parental cell line, in comparison to a DMSO solvent control (Figure 4A). However, PDEi did not have any further inhibitory effect on the low incidence of tip-to-base symmetric beats in Δ*CARP1;* this mutant showed no overall preference for beat type and readily switched between them (Figure 3F and Figure 4A). Introduction of an episomal CARP1 copy into the Δ*CARP1* cell line restored symmetric tip-to-base beat incidence to near parental levels in the DMSO control and recovered sensitivity to PDEi (Figure 4A). These data suggest that high cAMP concentrations resulting from PDE inhibition alter the balance of waveform proportions and that CARP1 may be involved in sensing this signal.

**Figure 4.**
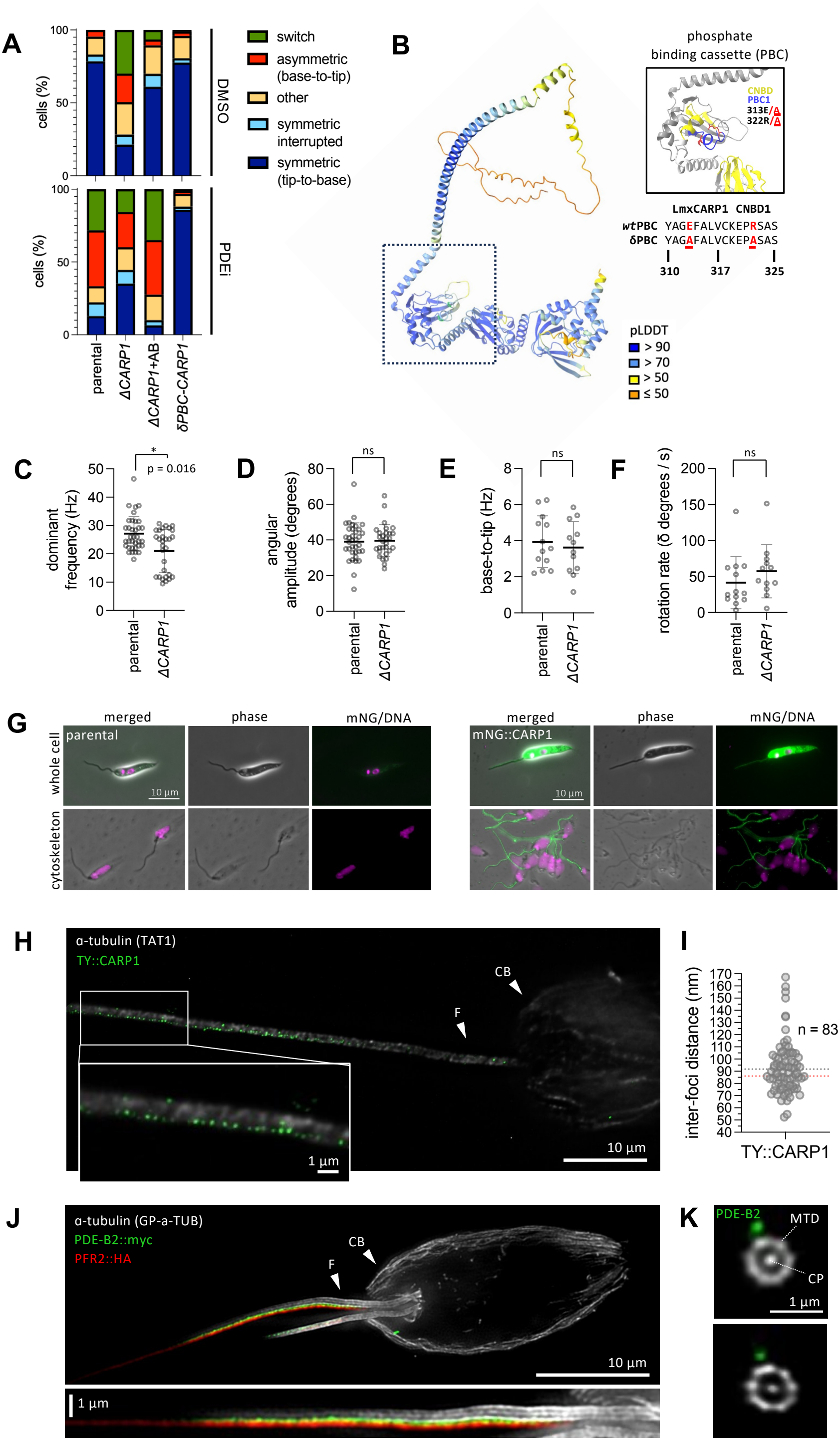
Phenotype of CARP1 mutants and location of CARP1 and PDE-B2 within the flagellar cytoskeleton. **(A)** Comparison of waveform instances for the parental control, the gene deletion mutant Δ*CARP1*, the addback control Δ*CARP1*+AB and the δ*PBC-CARP1* cell lines. Cells were either treated with 0.1% DMSO only or 10 μM PDEi. A minimum of 80 cells were observed for each mutant. Dark blue, symmetric tip-to-base; light blue, interrupted symmetric tip-to-base; red, asymmetric base-to-tip; green, switching between symmetric tip-to-base and asymmetric base-to-tip; orange, anything “other” that does not fall under the other categories. **(B)** Protein structure of LmxCARP1 predicted with Alphafold 2, using rank 1 model 3, standard pLDDT colouring and ChimeraX for visualisation (Meng et al., 2023). The residues mutated within the canonical phosphate binding cassette (PBC) of PBC1 are highlighted in the boxed inset (Figure 1E). Colouring; CNBDs yellow, target residues for mutations in red, PBC1 sequence in blue. **(C-F)** Waveform parameters of parental control and Δ*CARP1* cells: **(C)** Dominant beat frequency (Hz) of symmetric tip-to-base waves **(D)** Angular amplitude (degrees) of symmetric tip-to-base waves. **(E)** Frequency (Hz) of asymmetric base-to-tip beats. **(F)** Rotation rate (δ degrees/second) of cells performing asymmetric base-to-tip beats. Statistical significance was determined with a Mann-Whitney U test. ns = not-significant. p-value boundary: * <0.05. **(G)** Fluorescence microscopy images of untagged parental (left panel) and cells expressing mNG::CARP1 (right panel), showing whole live cells (upper row), and detergent-extracted cytoskeletons (lower row). From left to right, merged phase contrast and fluorescence image, phase contrast, DNA fluorescence (magenta) merged with mNG fluorescence (green). **(H)** Ultrastructural expansion microscopy images of *L. mexicana* promastigotes expressing TY_10_::CARP1. Green, signal from anti-TY antibody; grey, α-tubulin stained with antibody TAT-1. The inset shows an enlarged view of the periodic TY::CARP1 signal. **(I)** Quantification of the inter-foci distance, corrected for the local expansion factor. The expansion factor was determined by the width of the axonemal tubulin stain and an assumed axoneme width of 220 nm. Grey and red dotted lines denote the average and modal inter-foci distance, respectively. Measurements derived from 5 cells (Supplementary Figure 4A, Supplementary Table 4 for raw numbers). **(J)** Ultrastructural expansion microscopy images of *L. mexicana* promastigote expressing PDEB2::myc and PFR2::HA. Green, signal from anti-myc antibody; red, signal from anti-HA antibody; grey, α-tubulin stained with antibody TAT-1. The lower panel shows an enlarged view of the computationally straightened flagellum. **(K)** View of two axonemes captured perpendicular to the imaging plane, stained with anti-myc (green) and α-tubulin (grey) antibodies. The PDEB2::myc signal appears as a focal point adjacent to the axonemes. Abbreviations: F, flagellum. CB, cell body. MTD, microtubule doublet. CP, central pair.

Next, we asked whether mutating the conserved glutamate and arginine residues within the PBC of both alleles of CARP1 to alanine (E313A R322A) would be enough to render CARP1 blind to cAMP (Figure 4B). Illumina whole genome sequencing of the resulting cell line, named δ*PBC-CARP1,* confirmed homozygous mutagenesis of the target residues with no other alterations to the spanning locus (Supplementary Figure 3C). δ*PBC-CARP1*, underwent primarily symmetrical tip-to-base beats under DMSO solvent treatment, similar to the parental cell line (∼80% symmetric wave instances). Unlike the parental cell line, it showed no change in response to PDEi (∼85% symmetric wave instances), suggesting this mutant is indeed blind to elevated cAMP levels (Figure 4A). Since mutations were designed to prevent cAMP binding (Bachmaier et al., 2019; Berman et al., 2005; Hendrickson et al., 2004; Ober et al., 2024), the observed phenotype thus suggests that CARP1 is a direct downstream transducer of a cAMP signal that controls waveform switching.

The δ*PBC-CARP1* phenotype has similarities and differences to Δ*CARP1*. Both are insensitive to PDEi, reflecting the importance of the CARP1 PBC for cAMP sensitivity. Contrastingly, the absence of CARP1 reduces the prevalence of symmetrical tip-to-base waveforms while mutation of the PBC alone does not. To gain further insights into the Δ*CARP1* phenotype, we measured the beat frequency (Figure 4C) and amplitude (Figure 4D) of the symmetric tip-to-base waves of Δ*CARP1* (Fochler et al., 2025; Walker et al., 2019; Walker and Wheeler, 2019), and the beat frequency and resulting cell rotation rate of the PDEi-induced asymmetric beat (Fochler et al., 2025), in comparison to the parental cell line. Only the symmetric tip-to-base beat frequency of Δ*CARP1* differed significantly from the parental control, with a reduced beat frequency and bimodal distribution (Mann Whitney test, p = 0.0153) (Figure 4C). The tip-to-base symmetrical beat is therefore not only less prevalent, but also defective in frequency, suggesting that presence of CARP1 protein promotes or stabilizes effective tip-to-base flagellar beating. The frequency of the base-to-tip beats and the rotation rate of cells undergoing base-to-tip beats was unchanged in Δ*CARP1* mutants (Figure 4E, F). Thus, while CARP1 is implicated in promoting a waveform switch, these data suggest that CARP1 itself is not required for the execution of normal base-to-tip beats once a switch has occurred.

### Sub-flagellar localisation of PDE-B2 and CARP1

We next explored at higher resolution where PDE-B2 and CARP1 are situated in the flagellum. First, we subjected mNG::CARP1 expressing cells to detergent extraction to probe whether any of the signal remained insoluble. From this, we saw that the cell body localising fraction was detergent soluble whilst a proportion of mNG::CARP1 remained tightly associated with flagellar cytoskeletons (Figure 4G). Next, we applied <u>u</u>ltrastructure <u>ex</u>pansion <u>m</u>icroscopy (U-ExM) (Gambarotto et al., 2021). We generated cells co-expressing proteins endogenously fused with epitope tags for U-ExM immunofluorescence: PFR2::HA (as a maker for the PFR outer domain) and PDE-B2::myc or TY::CARP1. Anti-α-tubulin immunofluorescence provided an additional reference structure. Signal corresponding to TY::CARP1 appeared to follow a line of periodic foci along a sub-set of microtubule doublets only (Figure 4H) (inter-focus average and modal distance 92, 86 ± 21.4 nm standard deviation, expansion correction based on axoneme width, see Methods) (Figure 4I, Fig. S4). The signal corresponding to PDE-B2::myc, was sandwiched between the PFR2 and α-tubulin signal (Figure 4J), suggesting localisation to the inner/middle PFR domain or the PFR-axonemal connectors (PAC) (Gabriel et al., 2024; Imhof et al., 2019). Cross-section views of the flagellum showed this PDE-B2 signal as a single focal point adjacent to one or two microtubule doublets (Figure 4K). This corroborates previous work describing the PDE-B isoforms to reside in the PFR structure (Oberholzer et al., 2007), and shows that this key cAMP modulating protein with a role in waveform switching is enriched in the distal flagellum.

### cAMP causes persistent backwards swimming and subsequent lethality in bloodstream form trypanosomes

CARP1 was originally identified in a genome-wide RNAi screen in *T. brucei* bloodstream forms (TbBSF) for resistance to PDE inhibition, which in TbBSF is lethal (Gould et al., 2013). We treated *Leishmania* and TbBSF with 10 μM PDEi for 10 minutes and confirmed that this resulted in an increase in cAMP in both species, to 9.6- and 7.5-fold above basal levels, respectively (Figure S5A). Prolonged exposure was lethal to TbBSF (Figure S5B); by contrast *L. mexicana* remained viable in the presence of 0.1-10 µM PDEi and proliferated at the same rate as the untreated control (Figure S5C). Although PDE inhibition is lethal only in TbBSF, we anticipated similar flagellar biology in *Leishmania* and TbBSF, since these trypanosomatids are relatively closely related (with sequence divergence among flagellar components comparable to that between vertebrate flagellar proteins). We next tested the hypothesis that PDE inhibition causes the same flagellum waveform switch in both *Leishmania* promastigote forms and TbBSF but with very different fitness costs.

Since the waveform switching effect of PDEi is immediate in *Leishmania*, we observed the response of TbBSF to acute PDEi exposure and found that it changed the direction of swimming from almost entirely forward swimming, to almost entirely backwards swimming within 10 minutes, in a dose-dependent manner (Figure S5D). TbBSF forward swimming is driven by a tip-to-base waveform (Bargul et al., 2016; Heddergott et al., 2012) while base-to-tip waveforms drive backwards swimming (Bargul et al., 2016; Heddergott et al., 2012), indicating that PDEi caused a waveform switch. To determine whether lethality may be a consequence of backwards swimming, cells were observed hourly for 8 hours following addition of PDEi, to track progression through the cell cycle (by counting the number of nuclei, N, kinetoplasts, K) and monitoring swimming direction and number of flagella, F. In the DMSO-treated control, the proportion of cells in each cell cycle stage remained constant, with ∼75% 1K1N cells, indicating unchanged asynchronous progression through the cell cycle, and forward swimming dominating (Figure 5A). With PDEi treatment, backwards swimming dominated throughout the 8-hour time course. The number of 1K1N cells decreased, while cells with >1N1K increased. By 5 hours, a plurality were 2K2N (Figure 5B, C, Movies S1-6). By 8 hours, most cells had >2 K or N number (‘other’; Figure 5B,C). This is consistent with a scenario whereby cells that reached the 2K2N stage failed to undergo cytokinesis and aberrantly enter the next cell cycle.

**Figure 5.**
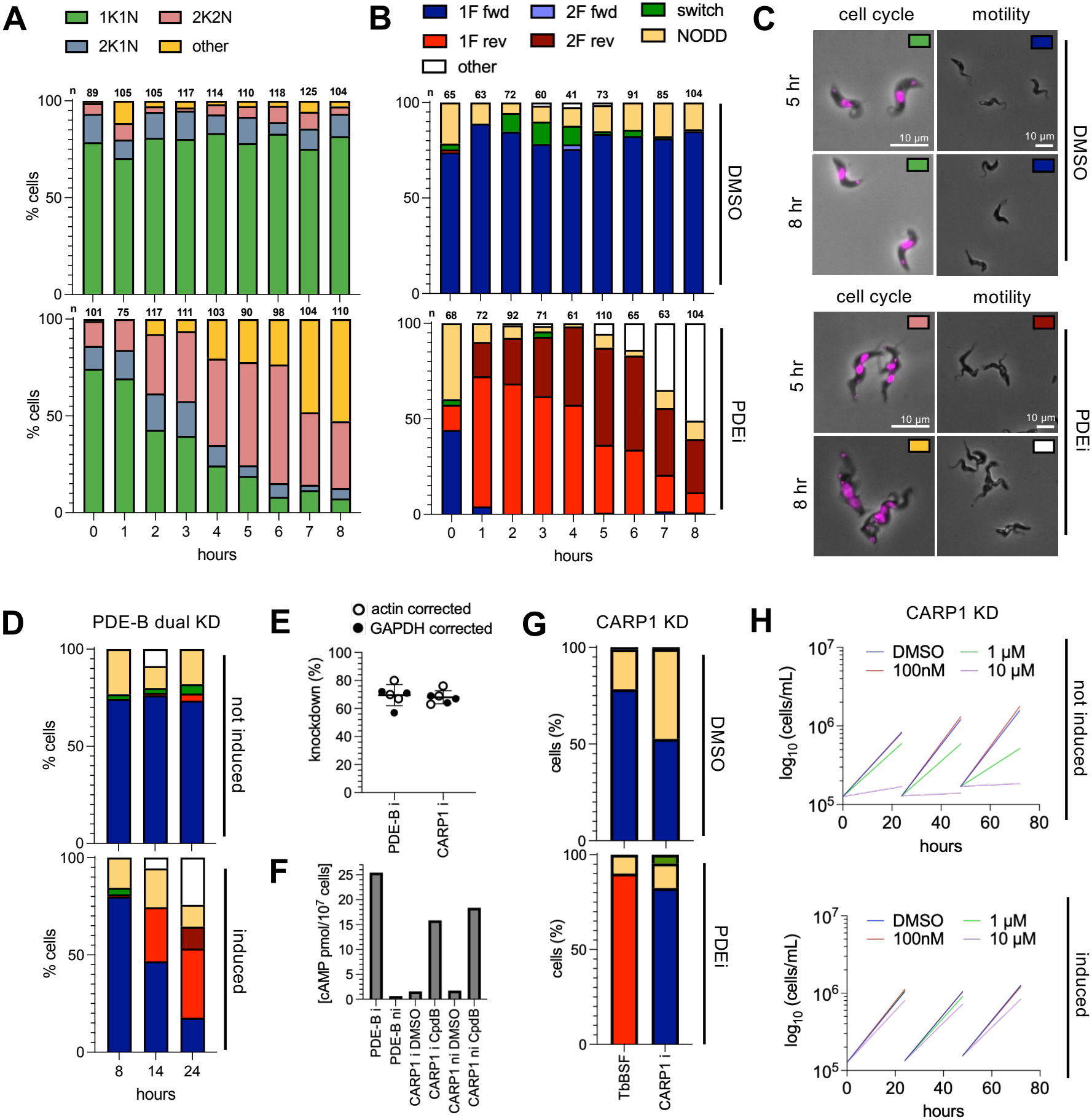
The effect of pharmacological and genetic perturbation of PDEB and CARP1 signalling on TbBSF motility, division and growth. **(A)** Cell cycle analysis of TbBSF treated with 0.1% DMSO or 10 μM PDEi over the course of 8 hours. For each cell the number of kinetoplast (K) and nuclei (N) was counted. The category ‘other’ includes all cells with an abnormal number of K or N (<1 or >2). The number of analysed cells is indicated above the bars. **(B)** Swimming direction of TbBSF treated with 0.1% DMSO 10 μM PDEi treated conditions over the course of 8 hours. Swimming direction categories were: forward displacement with one visible flagellum (1F fwd) or two visible flagella (2F fwd), reverse displacement with one visible flagellum (1F rev) or two visible flagella (2 rev), cell presenting both forward and reverse displacement directions during the observation time (switch), cell with no obvious displacement direction (NODD), abnormal cell morphology, including >2 visible flagella (other). **(C)** Representative cells for the most abundant categories after 5 and 8 hours in DMSO or 10 μM PDEi. The coloured box indicates cell cycle stage or swimming direction, as for (A) and (B). Left images, merged phase contrast image and DNA fluorescence (magenta). Right images, snapshots from videos (taken from Supplementary movies). DNA stain in magenta. **(D)** Swimming direction of TbBSF at 8, 14 and 24 hours after induction of RNAi of PDE-B1 and -B2 (PDE-B dual KD), and non-induced controls. Colours as in B. **(E)** qPCR quantification of PDE-B and CARP1 KD at 14 hours and 5 days post induction respectively, normalised to actin (open circles) and GAPDH (filled circles) control transcripts. Each point represents one independent cell line and tree technical replicates (see Methods). **(F)** ELISA quantification of whole cell cAMP in PDEB dual KD populations at 14 hours post induction (PDEB i), non-induced controls (PDEB ni), CARP1 KD populations at 5 days post induction (CARP1 i) treated with 0.1% DMSO or 10 μM CpdB (PDEi) and non-induced controls (CARP1 ni) treated with 0.1% DMSO and 10 μM CpdB (PDEi). Data represents technical duplicates. **(G)** Swimming direction of CARP1 KD cells and the parental control (TbBSF) treated with 0.1% DMSO or 10 μM PDEi. Colours as in B. **(H)** Growth curves of the CARP1 RNAi cell line. Non-induced populations (CARP1 ni, top) and populations where RNAi induction was initiated 5 days before the start of the growth curve (CARP1 i, bottom) were grown in the presence of 0.1% DMSO, 100 nM, 1 μM or 10 μM CpdB (PDEi) for 72 hours. The cells density was counted and the cultures were diluted back to ∼1×10^5^ cells/ml every 24 hours.

To test whether other methods that elevate cAMP cause a similar phenotype of backwards motility followed by lethality, we tested responses to the PDE inhibitors dipyridamole and sildenafil and the cell permeable cAMP analogue 8-CPT-cAMP. Since these compounds were reported as trypanocidal (Gould et al., 2013), we measured their IC50 (Figure S5E) and tested their effect on motility. CpdB had an IC50 of 1.1 μM and treatment with 10 μM had the strongest effect on motility, preventing any forward swimming (Figure S5D, F). Exposure to 100 μM dipyridamole (IC50 of 35 μM), was comparably effective at reversing swimming direction, with only a small proportion of cells still swimming forward (Figure S5D, E). 250 μM 8-CPT-cAMP (IC50 55.24 μM) and 200 μM sildenafil (IC50 102.8 μM) also induced backwards swimming but in a minority of the population (Figure S5D). All compounds could inhibit forward displacement and promote reverse motility, however at the tested concentrations CpdB was most effective, which may be due to its lower IC50.

These results show that elevated cAMP induces waveform switching in both *L. mexicana* promastigotes and *T. brucei* bloodstream forms. Elevated cAMP causes the TbBSF to reverse their swimming direction within the order of minutes, preceding cell cycle defects and lethality within the order of hours.

### Backwards swimming is driven solely through cAMP-CARP1

Similar to the lethal effect of pharmacological PDE inhibition, dual RNAi knockdown (KD) of PDE-B1 and PDE-B2 was previously also found to cause lethality in TbBSF (Gould et al., 2013). We next tested whether KD of these PDEs also caused backwards swimming using a tetracycline-inducible PDE-B RNAi cell line. At 14 hours after induction of PDE-B KD, only half of the cells swam forwards and around one quarter swam persistently backwards (Figure 5D); at that time point, PDE-B transcripts were reduced by ∼70% (Figure 5E) and whole-cell cAMP increased 40-fold (Figure 5F). At 24 hours post induction, backwards swimming dominated and many cells showed abnormal multi-flagellated morphologies indicative of cell division defects (Movies S7-10). Growth curves of the PDE-B RNAi cell line showed that the non-induced cells grew at the same rate as the parental control while the PDE-B KD population ceased to proliferate 24h post induction (Fig. S5F). This phenotype was in stark contrast to the dual gene deletion of PDE-B1 and -B2 in *L. mexicana*, which had no effect on the growth rate of promastigotes (Fig. S5G).

Depletion of CARP1 was previously shown to protect against the lethal effect of PDE inhibition in TbBSF (Gould et al., 2013). To test whether the depletion of CARP1 also prevented backwards swimming, we studied the effect of tetracyclin-inducible CARP1 KD on swimming direction and cell viability, with and without PDEi. 5 days after induction, CARP1 transcripts were diminished by two thirds (Figure 5E) and resulted in a reduction in persistently forward swimming cells (from 75% to 50%) but no persistent backwards swimming was seen (Figure 5G). Upon treatment with PDEi, the parental population switched almost completely into backwards swimming (∼90%). Contrastingly, cells depleted of CARP1 did not swim backward, and instead increased the proportion of forward swimming cells from 50% to 80% (Figure 5G, Movies S11-14). Prolonged treatment with PDEi no longer proved lethal to CARP1 depleted cells (Figure 5H), even though they experienced a 10-fold increase in cAMP levels (Figure 5F).

Together these results suggest that CARP1 is the sole transducer of the cAMP signal that causes backwards swimming and subsequent lethality in TbBSF. Moreover, they support the hypothesis that in both trypanosomatid species CARP1 transduces the cAMP signal that causes the flagella to switch their beat type to a dominant base-to-tip waveform.

### A model for a cAMP pathway for waveform switching from cAMP to axonemal dyneins

Our recent systematic screen probing the contribution of individual dyneins to both tip-to-base symmetric and base-to-tip asymmetric waveform-types highlighted a subset of inner dynein arms were required for normal waveform switching response downstream of a cAMP signal (Fochler et al., 2025). Δ*IDAd-HC* had a severe specific base-to-tip asymmetric beat defect, Δ*IDAa-HC* less severe and Δ*IDAf* a distinct and very severe defect, either in switching or base-to-tip beat propagation (Fochler et al., 2025). We propose that IDAd, IDA*f* and IDAa, form a hub within the 96-nm repeat where the cAMP signal, transduced though CARP1, converges to execute waveform switching (Figure 6).

**Figure 6.**
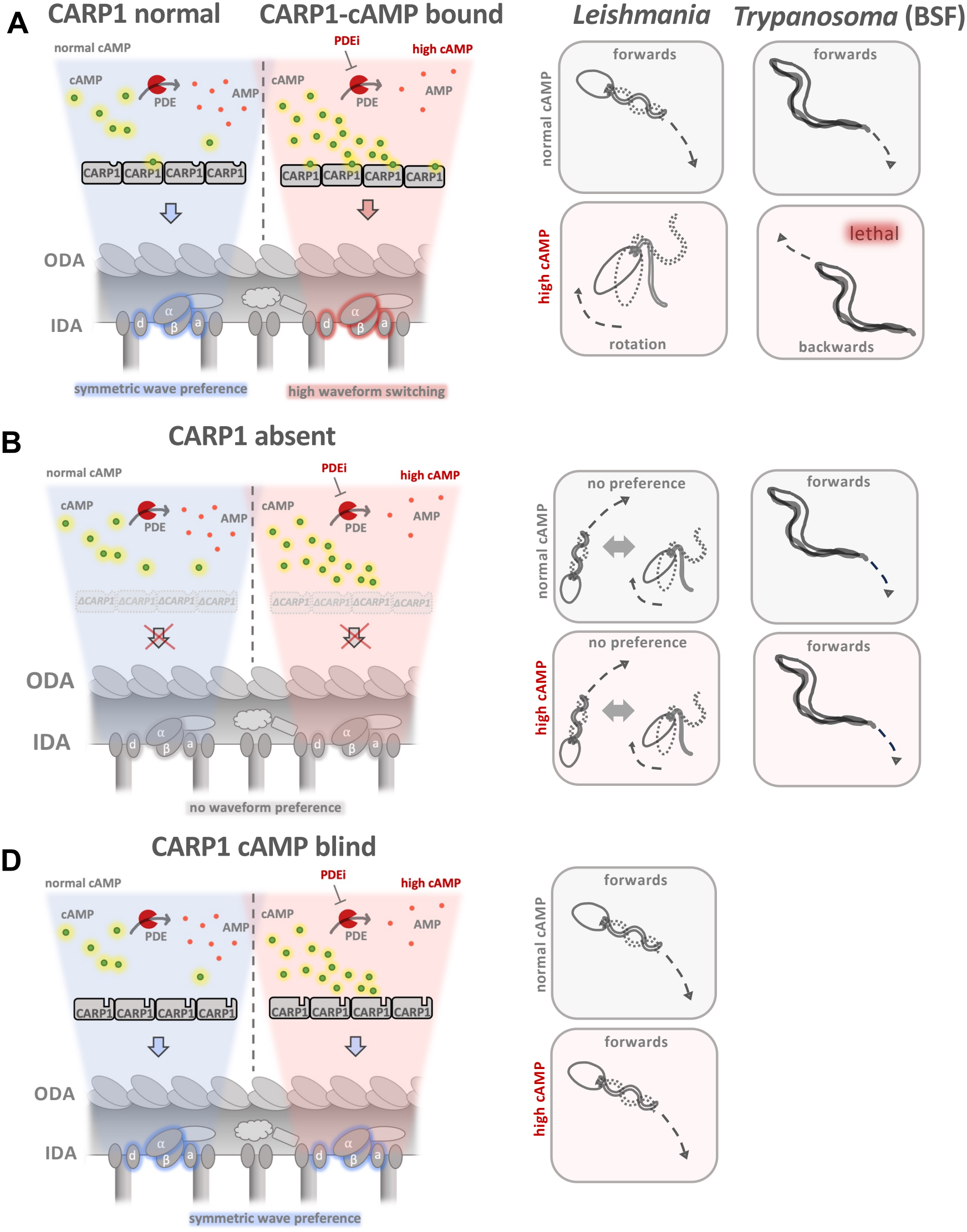
A model for cAMP triggered waveform-switching in a motile flagellum. Cartoon schematics representing the axonemal 96-nm repeat highlighting the proposed converging point for an upstream cAMP signal at the IDAa-IDA*f*-IDAd dynein arms in conditions of **(A)** normal cAMP baseline, **(B)** artificially elevated cAMP with PDEi treatment, **(C)** normal and artificially elevated cAMP signal upstream of an absent CARP1 signal transducer, **(D)** normal and artificially elevated cAMP signal upstream of a mutated cAMP-blind CARP1 transducer. On the left of each condition is a representative schematic of waveform and swimming modes for *Leishmania* promastigotes and Trypanosoma bloodstream forms where experimentally explored.

## Discussion

The fundamental principles of movement within motile cilia are highly conserved from protists to plants and mammals. How a conserved structural repeat unit can generate diverse waveforms, rapidly switch waveform-type in response to environmental cues and second messengers, and how these signals modulate dynein motor dynamics to produce complex behaviours remains poorly understood. The second messenger cAMP influences waveform reversal in demembranated *Leishmania* flagella (Mukhopadhyay and Dey, 2016) yet since protein kinase A of trypanosomatids is not activated by cAMP (Bachmaier et al., 2019), it remained unclear how cAMP signals are transduced. Here, we identify components of a cAMP signal transduction pathway that regulate swimming speed and waveform switching in the motile flagella of kinetoplastids.

Protein tagging and gene deletion mutant analysis revealed that flagellar-tip RAC-a2 and PDE-A, -D work opposingly to modulate swimming speed, while CARP1, distributed along the flagellum, acts downstream of PDE-B to promote propagation of either tip-to-base or base-to-tip waves. It was shown that CARP1 binds to cAMP *in vitro* (Bachmaier et al., 2023; Jager et al., 2014) and we found that mutation of conserved residues within the CARP1 PBC abolished cAMP-dependent waveform switching, supporting CARP1 as a *bona fide* cAMP signal transducer. By comparing the phenotypes of Δ*CARP1* and cAMP-blind δ*PBC-CARP1*, we propose a model for the function of CARP1 as a sensor of cAMP concentration that determines waveform prevalence (Figure 6). In this model, cAMP is generated at the flagellum tip and degraded by PDEs in the distal flagellum. The balancing activities of ACs and PDEs and the diffusion of cAMP from the site of production determine the concentration of cAMP along the flagellum. The CARP1 protein can be in a cAMP-bound or unbound state. If the majority of CARP1 proteins are devoid of cAMP (due to low cAMP concentration, or inability to bind), the tip-to-base beat dominates; the CARP1 protein itself is required to stabilise the symmetric tip-to-base waveform. A high concentration of cAMP increases the fraction of cAMP-bound CARP1, promoting waveform-switching. In the absence of CARP1, waveform preference is abolished, with flagella equally likely to perform base-to-tip or tip-to base beats. Downstream of the CARP1-transduced cAMP signal are the axonemal dyneins IDAd, IDA*f* and IDAa, which are required for the execution of normal base-to-tip beats in response to elevated cAMP (Fochler et al., 2025), and possibly ODAs, which are essential for the generation of normal tip-to-base beats (Baron et al., 2007; Branche et al., 2006; Edwards et al., 2018; Engstler et al., 2007; Fochler et al., 2025). Interestingly, three more proteins identified in the screen for cAMP response proteins in *T. brucei* (Bachmaier et al., 2023; Gould et al., 2013) are located at the base of radial spoke 3 (RS3), near IDAd (Fochler et al., 2025): CARP7 (Tb927.7.4510/LmxM.14.0210), the unnamed Tb927.7.4100/LmxM.14.0820 and CARP2 (Tb927.11.12860/LmxM.09.0780) are the kinetoplastid orthologs of conserved axonemal proteins that form the CCDC113/CCDC96/CFAP299 complex (Bazan et al., 2021; Fochler et al., 2025; Leung et al., 2025). These CARPs lack cAMP-binding domains, and could be contributing to the waveform switching mechanism downstream of CARP1.

To date, structures determined by single particle cryo-electron microscopy of *T. brucei* (Xia et al., 2025) and *L. mexicana* (Fochler et al., 2025) 96-nm repeats have not located CARP1. This suggests it could be restricted to specific doublets, e.g. within the PFR-axonemal connectors (PACs) (Imhof et al., 2019), and thus not detected in cryo-EM workflows that average densities from splayed microtubules, or alternatively, it may reside outside the axoneme. The periodic foci of CARP1 observed by U-ExM suggest it may be confined to only one of the nine microtubule doublets, possibly at the interface between axoneme and PFR, where PDE-B is also located. The distinct functions of the soluble or cytoskeleton-associated CARP1 pool, have remained unresolved and would require selective disruption of CARP1 domains to test.

Strikingly, our results show that elevated cAMP concentration causes waveform switching in a CARP1-dependent manner in both *Leishmania* and TbBSF, driving cell rotation in *Leishmania* and persistent backward swimming in TbBSF. The consequences are dramatically different: *Leishmania* continue to proliferate normally while TbBSF enter an ultimately lethal cycle of failed cytokinesis and endoreduplication of organelles. The mechanism underlying lethality following PDE-B inhibition in TbBSF (Oberholzer et al., 2007; Zoraghi and Seebeck, 2002) and the protective effect of removing CARP1 (Gould et al., 2013) has remained unclear. Here we found that a switch of flagellar beat direction is the earliest observed cellular response to elevated cAMP levels. This effect occurs within minutes, is sustained for hours to days and dependent on CARP1. Wild type *T. brucei* and *T. congolense* bloodstream forms have been documented to swim persistently backwards in a crowded environment or viscous medium (Bargul et al., 2016; Heddergott et al., 2012), indicating that backward motility is not in itself detrimental over a timescale of seconds. Our data suggests that remaining locked in this state for hours prevents cytokinesis within the first cell cycle.

Cytokinesis failure, endoreduplication of organelles and cell death is the common end point when TbBSF motility is irreversibly perturbed (Broadhead et al., 2006; Marques et al., 2022; Ralston and Hill, 2006). The movement of flagella facilitates the abscission of daughter cells in diverse eukaryotes including *Giardia* (Hardin et al., 2017), *Tetrahymena* (in a process called rotokinesis (Brown et al., 1999)) and *T. brucei* procyclic forms (Ralston et al., 2006). The phenotypes of TbBSF are more complicated, since defects occur in some mutants before the initiation of cytokinesis (e.g. RNAi of PFR2 and TAX1 (Broadhead et al., 2006)). Beating bloodstream-form flagella are highly interlinked with membrane and cytoskeletal structures (Sunter and Gull, 2016) and motility has a profound effect on the distribution of TbBSF cell surface proteins: forward swimming facilitates rapid turnover of the variant surface glycoprotein (VSG) coat by pushing IgG-VSG complexes towards the posterior located flagellar pocket, while backward swimming accumulates the IgG-VSG complexes at the opposite pole (Engstler et al., 2007). Cell movement could influence the spatial positioning of other proteins, as shown for cytokinesis regulators of the CIF1 complex, which failed to localize to the new FAZ upon knockdown of TbIAD5-1 (IDAg) (Zhang et al., 2019). PDE inhibition results in partially ingressed cleavage furrows and abscission failure (de Koning et al., 2012). Since these cells remained highly motile, but in reverse, this suggests that pulling apart of daughter cells requires forward movement. Further studies to define how mechanical forces generated through flagellar beating affect the positioning of cytokinesis regulators, patterning of cell structure and daughter cell segregation will be informative.

Since *Leishmania* viability is insensitive to altered motility, mechanisms of waveform switching can be studied independent of viability effects. Future work should define how CARP1 transmits the cAMP signal to dynein motors and how the activities of IDAd, IDAa and possibly IDA*f* (Fochler et al., 2025) result in wave reversal. ODA loss enhances reverse wave incidence in *T. brucei* (Baron et al., 2007; Branche et al., 2006; Edwards et al., 2018), while deletion of outer dynein arms in *Leishmania* (ODA) resulted in loss of high frequency tip-to-base beats and altered the shape but not the frequency of the base-to-tip wave induced by PDEi treatment, causing a near-symmetric base-to-tip beat (Fochler et al., 2025). Our data indicates that CARP1 is needed for a high prevalence of sustained tip-to-base beating. A high cAMP signal may tip the balance of ODA/IDA activity, communicated e.g. via outer-inner dynein links (Walton et al., 2023), permitting IDA-driven reverse beats to dominate. While species outside the Euglenozoa appear to lack CARP1 orthologs, cAMP-CARP1 transduction utilizes a conserved cAMP binding domain; elucidating how its cAMP occupancy alters the state of conserved 96-nm repeat structures may uncover common principles of second-messenger driven dynein regulation.

## Methods

### Cell culture

Promastigote form *L. mexicana* (WHO strain MNYC/BZ/62/M379) were grown in a 27 °C, 5% CO_2_ humidified incubator in M199 medium (Life Technologies) supplemented with 2.2 g/L NaHCO_3_, 0.005% haemin, 40 mM 4-(2-Hydroxyethyl)piperazine-1-ethanesulfonic acid (HEPES) pH 7.4 and 10% fetal calf serum (FCS). *L. mexicana* Cas9 T7 (Beneke et al., 2017) was cultured in M199 supplemented with 50 μg/ml Nourseothricin Sulphate and 32 μg/ml Hygromycin B, with regular sub-passaging.

*T. brucei* New York single marker (NYsm) monomorphic bloodstream forms (Wirtz et al., 1999) were grown in HMI-9 (Hirumi and Hirumi, 1989) supplemented with 10% FBS at 37°C and 5% CO_2_ with regular sub-culturing to maintain cultures between 1×10^4^-2×10^6^ cells/mL.

### Growth Curves

Growth curves of *Leishmania* promastigotes and TbBSF were all performed under standard cell culturing conditions for each respective species (see above). Mid-logarithmic growth cells were seeded into 5 mL M199 in vented cap culture flasks for *Leishmania* promastigotes and 2 mL HMI-9 in flat bottom wells for TbBSF, to achieve a final density of 5×10^5^ cells/mL. In conditions where cells were grown in the presence of a compound, the M199 or HMI-9 were supplemented with the respective compound concentration or relevant compound vehicle (e.g. DMSO) and filter sterilised through a 0.22 μm filter prior to experimental set up. In conditions where TbBSF CARP1 KD induced cell lines were grown in the presence of PDEi (Figure 5G-H), cells were grown in HMI-9 supplemented with tetracycline for 5 days prior to the initiation of the growth curve or motility phenotyping. For continuous growth curves, cell culture densities were measured at 24-hour intervals using the CASY Cell Counter (CASY TTT, OLS OMNI Life Science). For non-continuous growth curves, cell cultures were sub-passaged to 5×10^5^ cells/mL after each 24-hour cell density measurement. All growth curves were plotted in GraphPad Prism version 10.4.1 (GraphPad Software, Boston, Massachusetts USA).

### Gene deletion and tagging with CRISPR-Cas9

The LeishGEdit method described in (Beneke and Gluenz, 2019; Beneke et al., 2017) was used for CRISPR-Cas9 mediated gene deletion and tagging with mNeonGreen using pPLOT-mNG. Primers sequences were taken from www.LeishGEdit.net. For the highly similar PDEB1 and PDEB2 sequences, primers were designed manually for the diagnostic PCR validation of gene deletions (Supplementary Table 2A).

### Mutagenesis of the CARP1 PBC1

For the endogenous mutagenesis of the CARP1 PBC1, a co-CRISPR strategy was used where a puromycin drug resistance cassette was integrated into the 18S rRNA (SSU) locus in parallel to the integration of a markerless repair template targeted to the CARP1 PBC1.

The 93 nt repair template containing the desired 313E/A and 322R/A mutations, a mutated PAM site and 30 nt homology flanks for integration into the PBC1 of CARP1 was generated by combining complementary oligos dPBC_repair_temp_fwd and dPBC_repair_temp_rev, taking 10 μl each from 100 μM stock solutions. The mix was heat sterilised for 5 minutes at 94 □. A donor DNA containing a puromycin resistance cassette with 30 nt homology flanks for integration into the ribosomal SSU locus (Bolhassani et al., 2011) was amplified from plasmid pTPuro (Beneke et al., 2017) with primers Lmx_18S-SSU_fwd and Lmx_18S-SSU_rev. EuPaGDT (Peng and Tarleton, 2015) was used to design all custom sgRNAs (Supplementary Table 2B). The sgRNA templates were generated as described in (Beneke et al., 2017), using oligo dPBC_sgRNA1 to target double-strand breaks to CARP1 PBC1 and oligos Lmx_18S-SSU_sgRNA1, Lmx_18S-SSU_sgRNA2 to produce double-strand breaks in the SSU locus. All donor DNAs and sgRNA templates were combined prior to transfection.

Transfections in cuvettes were performed exactly as described in (Beneke and Gluenz, 2019), with limiting dilution and puromycin addition at 16 hours post electroporation. Emerging puromycin-resistant cells (assumed to be clonal) were passaged twice in M199 supplemented with puromycin before genomic DNA was extracted from four randomly picked clonal cell lines for genotyping using PCR to amplify a DNA fragment spanning the targeted mutation site. The PCR was run with primers dPBC_span_fwd and dPBC_span_rev and the PCR Bioscience Verifi 2X master mix according to manufacturer’s instructions. The PCR product was bead-purified and its sequence determined by Sanger sequencing with the downstream reverse primer dPBC_span_rev (resulting sequences are shown in Supplementary File 3). The resulting δ*PBC-CARP1* mutant was subjected to whole genome Illumina sequencing to ensure no local genomic aberrations had occurred (Supplementary Figure 3C).

### Addback generation

The CARP1 (LmxM.31.2530) coding sequence was amplified by PCR from 30 ng *L. mexicana* genomic DNA, using primers (sequences in Supplementary Table 2C) that added two tandem c-myc sequences to the 5’-end. The PCR product was inserted into the pRM005-derived pTAdd plasmid vector (Beneke et al., 2017) via *Spe*I and *Eco*RI restriction sites to generate plasmid pTAdd-CARP1. Correct integration was confirmed by Sanger sequencing. 5×10^6^ *L. mexicana* Δ*CARP1* cells were transfected with 2 μg of pTAdd-CARP1. 25 μg/ml Phleomycin was added 6 hours after transfection cells were cultured under drug selection for a minimum of three culture passages (∼2 weeks). Cells were grown in drug-free medium for one day prior to motility measurements.

### RNA interference in bloodstream form *Trypanosoma brucei*

To generate cell lines for knockdown (KD) of PDEB and CARP1 by RNAi, RNAi KD cassettes were generated by PCR amplification of a 300 nt sequence fragment common to PDEBs, or a 508 nt fragment of CARP1 (see Supplementary Table 2D for primer sequences) and inserting the fragments twice into a tetracycline-inducible modified pLew100 expression vector (Bochud-Allemann and Schneider, 2002) containing a stuffer sequence, to generate a construct for the expression of a hairpin loop structure. The resulting plasmids (pFC4-RNAi-PDE-B and pFC4-RNAi-CARP1) were sequenced. 20 μg of plasmid was linearised with *Not*I, and integrated into the genome of the TbBSF NYsm parental cell line (Wirtz et al., 1999) by homologous recombination, following the electroporation protocol described in (Beneke et al., 2017). The non-clonal populations from each transfection and two clonal cell lines, obtained by limiting dilution after transfection, were maintained in HMI-9 medium supplemented with 25 μg/mL blasticidin-S-deaminase. KD was induced by addition of 10 μg/mL tetracycline.

### Live cell fluorescence imaging

For live cell imaging, cells were prepared as described in (Fochler et al., 2025) and immediately imaged with a Zeiss Axioimager.Z2 microscope with a 63× numerical aperture (NA) 1.40 oil immersion objective and a Hamamatsu ORCA-Flash4.0 camera. Promastigote cytoskeletons were prepared by centrifugation of 1×10^7^ cells at 800 g for 5 minutes, washing the pellet thrice with phosphate buffered saline (PBS), then resuspending in 100 µl PEME buffer (100 mM PIPES, 100 nM EDTA, 1 mM MgSO_4_, 2 mM EGTA). The cell suspension was then left for 10 minutes to settle on a glass slide inside a humid chamber. Excess liquid was removed and 100 µl PEME with 1% (v/v) Nonidet-P40 was added to the slide for 5 minutes. Excess liquid was gently removed by pipetting and the slide washed three times with PEME containing 10 mM Hoechst 33342. A coverslip was placed on top and the sample was imaged as describe above.

### Ultrastructure expansion microscopy (U-ExM)

The protocol for expansion microscopy was adapted from the original work (Gambarotto et al., 2021) as described in (Fochler et al., 2026). For information on antibody source, dilution, pre- or post-gelation staining conditions, see Supplementary Table 3. Images were acquired using the Leica DM6000 with a 100× oil NA 1.32 and Leica DFC360 FX camera, or Nikon Ti2 with 100× oil objective NA 1.45 and sCMOS Kinetix camera. Images were deconvolved using Huygens software version 3.10 (Scientific Volume Imaging, The Netherlands, http://svi.nl) using the following parameters (Acuity: 0, SNR:19,0 30 iterations, background estimation: auto), then the maximum intensity z-projection taken unless otherwise indicated.

### Image processing and analysis

Fiji software (Schindelin et al., 2012) was used to process micrographs.

### Population motility assay

Swimming speed and directionality were measured from darkfield illumination microscopy videos using the method by (Wheeler, 2017) with the modifications described in (Beneke et al., 2019).

### Flagellar beat analysis

For *Leishmania,* promastigote waveform categorisation and Fourier waveform decomposition was performed as described in (Fochler et al., 2026). Manual measurements of asymmetric base-to-tip beat frequency and rotation rate and treatment of cells with PDEi prior to waveform analysis was done according to (Fochler et al., 2025). Following addition of PDEi or DMSO cells were always incubated for a minimum of 10 minutes (to measure the “acute” effect); longer treatments durations are specified in the figure legends where applicable.

For *T. brucei* swimming direction analysis, 1 mL of cell culture was centrifuged for 3 minutes at 1600 g, 950 μl of medium supernatant was then removed and the pellet was gently resuspended in the remaining volume. 1 μl of concentrated sample was placed on a glass slide as described in (Fochler et al., 2025). Videos of 5 seconds were captured either at 10 fps on a Leica DM6000 microscope, 20× dry objective NA 0.55 and Leica DFC360 FX camera or at 50 fps on a NikonTi2 with a sCMOS Kinetix camera using in phase contrast illumination and a 20× dry objective NA 0.5. Videos were analysed in Fiji by using the multitool to pin each cells position in frame 1, then manually categorised according to the swimming direction into forwards, backwards, no obvious displacement direction (NODD) or switching (a transition from forwards to backwards displacement, or *vice versa*) over the 5 second observation window.

### Definition of canonical and divergent phosphate binding cassette (PBC) reference panels

To curate a reference panel for the canonical and divergent phosphate binding cassettes (PBC and dPBC respectively), all non-mutated protein structures co-crystallised with cAMP were retrieved from protein data bank (PDB) (Consortium, 2019). InterProScan was used to locate the CNBD sequences within 35 co-crystal structures. Four proteins (PDB: 1LPC, 6GPR, 6LOQ, 6GQU) that did not contain a detectable CNBD were excluded. A total of 42 CNBDs from 31 different proteins were aligned. The alignment showed that almost all co-crystal structures representing diverse eukaryotic organisms matched a consensus PBC sequence consisting of a phenylalanine, glutamate, glycine, arginine, and alanine in positions 2, 3, 4, 13 and 15 respectively at above 95% conservation. The exception was *H. sapiens* CNG channel (PDB: 7RHG), which was excluded due to unusual residue insertions (Figure 1D-E, Supplementary File 1). Each of the *Leishmania* CNBD sequences were then aligned with the reference CNBDs for *Bos taurus* PKARI-α (PDB 4MX3), *Mus musculus* cyclic nucleotide-gated (HCN) channel (PDB 3U0Z) and *Plasmodium falciparum* PKA-R (PDB 5KBF) to identify the most likely PBCs within the *Leishmania* proteins. PBC sequences with residues GE and R in positions 3, 4 and 13 (Figure 1D) were termed canonical. Canonical sequences with additional negatively charged residues in positions 5, 6 were termed canonical-like, as this has been experimentally evidenced to clash with the hydroxyl group of cAMP (Bachmaier et al.; Ober et al., 2024).

As the divergent nature of kinetoplastid PKAR has been thoroughly detailed (Ober et al., 2024), we collated the divergent CNBD sequences of PKAR1 from 12 kinetoplastid species, and PKAR3 from 8 species. Aligning these 40 resultant sequences served as a divergent PBC (dPBC) reference panel with which to screen for additional divergent PBC sequences within predicted CNBDs (Figure 1D-E, Supplementary File 2).

Sequence logos were generated using the WebLogo tool (Crooks et al., 2004).

### Quantitative PCR (qPCR)

Total RNA was isolated from 5×10^7^ cells using the PureLink RNA Mini Kit (Invitrogen, 12183018A) and DNase I treated (New England Biolabs, M0303S) according to manufacturer’s instructions. RNA samples were cleaned using the Monarch RNA cleanup kit (New England Biolabs, T2040L). Reverse transcription was performed on 400 ng of RNA with the iScriptTM cDNA synthesis kit (Biorad, 1708890) according to manufacturers instructions, omitting the reverse transcriptase in samples used to control for DNA contamination. The cDNA was used for qPCR to amplify the sequence of the relevant RNAi targets and, for each sample, two “housekeeping” genes (GAPDH Tb927.6.4280 and actin Tb927.9.8880) for normalisation (primer sequences in Supplementary Table 2). 1 ng cDNA sample was used in each qPCR reaction using the SsoAdvancedTM Universal SYBR Green Supermix (Biorad, 1725270) according to the manufacturer’s protocol and run on a Biorad C1000 touch thermal cycler. All cDNAs were run in triplicates with each primer pair. The Cq values of the triplicate measurements were averaged, and normalised by subtracting each averaged Cq of the housekeeping gene. The relative abundance calculated using the formula 2^-ΔCq^. The values were plotted as percentage KD relative to the respective uninduced control sample, using GraphPad Prism version 10.4.1.

### Enzyme-linked Immunosorbent Assay (ELISA)

Samples for whole-cell cAMP measurements were treated as follows: to measure the effect of PDE inhibition, 3×10^7^ cells were incubated with 10 μM PDEi (CpdB) for 10 minutes at 37°C for TbBSF, or 28°C for *L. mexicana* promastigotes. Untreated controls were incubated in parallel with 0.1% DMSO. For RNAi KD experiments, the RNAi cell lines where incubated with (induced) or without (uninduced) 10 μg/mL tetracycline for the required number of hours. Samples of TbBSF NYsm parental cells incubated with or without tetracycline in parallel, were used to control for the potential effect of tetracycline on whole-cell cAMP.

TbBSF cells were harvested by centrifugation at 1600 g for 15 minutes at 4°C, *L. mexicana* promastigotes were centrifuged at 800 g for 15 minutes at 4°C. Whole-cell cAMP concentrations were quantified using a direct cAMP ELISA Kit (Enzo Life Sciences, #ADI-900-163A), with the acetylated sample option exactly as described in (Fochler et al., 2025).

### MTT Viability assay

MTT (3-[4,5-dimethylthiazol-2-yl]-2,5 diphenyl tetrazolium bromide) based assays were used to assess the effect of compounds on TbBSF viability. In flat bottom 96-well culture plates, rows A-G were filled with 100 μl TbBSF NYsm parental cells at 2-3×10^5^ cells/mL. To row H, 100 μl HMI-9 medium was added. Each compound stock range was prepared at 2x the final desired concentration range, such that the drug vehicle (DMSO) was never exceeding 0.1% final concentration. 100 μl of the 2x concentrated compounds were added to the cells in rows A-E, resulting in a final cell density of 1-1.5×10^5^ cells/mL and 1x compound concentration, with a minimum of 9 technical replicates per treatment condition. 100 μl HMI-9 medium with 0.1% DMSO, or HMI-9 alone depending on the relevant compound vehicle in each case, were added to rows G and H, which served as control for non-treated cell growth and medium-only control for data normalization, respectively. The plates were foil covered, and incubated in a humidified incubator at 37°C with 5% CO_2_ for 24 hours. 30 μl of filter-sterilised 5 mg/mL MTT in PBS was added to each well. The plate was resealed with foil and incubated for 4 hours at 37°C. To terminate the assay, 50 μl of 10% SDS was added to each well, and light absorption at 570 nm was measured with a spectrophotometer. Readouts were first corrected by subtracting the average from the medium-only wells. Using GraphPad Prism version 10.4.1, data was processed by running (i) row statistics to extract calculated means, standard deviation and number of measurements, (ii) normalisation of row statistics to the values for the non-treated control cells and (iii) a non-linear fit of normalised row statistics using the sigmoidal 4PL least squares fit dose-response of log[compound concentration].

### Whole genome sequencing

For the genome sequencing of cell lines, a maximum of 1×10^8^ cells/mL of exponentially growing *Leishmania* promastigotes were harvest by centrifugation for 5 minutes at 800 *g*. The Qiagen DNeasy Blood & Tissue Kit (69504) protocol was subsequently followed with two modifications. First, no proteinase K was added during sample lysis, and last, the sample was recovered in nuclease free water (Sigma W4502). Genomic DNA (gDNA) concentration was determined using Broad Range dsDNA Bioanalyser Qubit 4 Fluorometer according to kit instructions. Illumina DNA Tagmentation library preparation and sequencing was perfomed by Microsynth AG, Switzerland, using the MiCORE Resequencing service to generate 1 Gb raw data per sample with 2×150 bp reads.

Low quality sequencing reads were removed (20 Phred Score cut off), and adaptors were trimmed from resulting fastq files using Trim Galore package (v2.3.0, https://github.com/FelixKrueger/TrimGalore). The BWA package (BWA-0.7.19 (r1273), https://github.com/lh3/BWA) was then used to map the cleaned reads to the *Leishmania mexicana* Cas9 T7 genome (Beneke et al. 2022). Integrative Genomics Viewer (IGV) was used to visualise the mapped genomes and generate Figures (Robinson, Thorvaldsdottir et al. 2011; Thorvaldsdottir, Robinson et al. 2013).

## Acknowledgements

Xiaojun Peng (University of Glasgow) contributed to the analysis of PBCs and generated supplementary figure 1. We thank Harry De Koning for the generous gift of Compound B, and for fruitful discussions on the CARP repertoire. Monoclonal antibodies BB2 and TAT1 were a gift from Keith Gull (University of Oxford) and the TbBSF NYsm parental cell line and pLEW100 plasmid vectors were provided by Sandro Käser and Torsten Ochsenreiter (University of Bern). Microscopy was performed on equipment supported by the Microscopy Imaging Center (MIC), University of Bern, Switzerland.

## Supplementary Figure Legends

**Figure S1. Domain architecture of putative cAMP signalling proteins.**

**(A)** Schematic depiction of protein domains predicted by InterProScan in the *L. mexicana* adenylate cyclases, phosphodiesterases and putative cyclic nucleotide/nucleoside transducers (PNUTs). Protein domain key on the left includes respective protein prediction identifiers and descriptions, protein length in amino acids (aa) is indicated on the right. **(B)** Identification and categorisation of phosphate binding cassettes (PBC) within predicted cyclic-nucleotide binding domains (CNBDs). Where multiple CNBDs are predicted in a protein, they are denoted as _1, _2, _3 after the gene ID, respective to the order found from the protein N-terminus. The PBC from *B. taurus* PKARI-α was used as canonical PBC reference. Green shading represents canonical PBCs (with the diagnostic GE and R residues highlighted in red), grey shading indicates canonical-like PBC (with the canonical GE and R residues and an additional E residue highlighted in black in a position likely to clash with cAMP binding (Ober et al., 2024)). Purple shading indicates similarity to non-cAMP binding dPBC, using *Lmex*PKAR1 as a reference sequence (Fochler et al., 2026). Red shading indicates sequences lacking most of all of the critical GE and R residues implicated in cyclic nucleotide or nucleoside binding.

**Figure S2. Localisations of putative cAMP signalling proteins.**

Micrographs showing the locaclisation of N- and C-terminally tagged proteins. **(A)** adenylate cyclases (AC), **(B)** phosphodiesterases (PDE) **(B’)** examples of promastigotes with strong PDE-B2::mNG cell body puncta in the posterior cell bodies, **(C)** <u>p</u>utative cyclic <u>nu</u>cleotide/nucleoside transducers (PNUTs). Magnified insets are always positioned bottom right of the respective micrographs. Abbreviabtions; LM, lysosomal microtubule. **(D)** Cell cycle-dependent localisations of PNUT51 **(E)** Cell cycle-dependent localisations of PNUT19. Stages of the *Leishmania* cell cycle were determined by the number of flagella (F), nuclei (N) and kinetoplasts (K). The merged images are overlays of phase contrast and fluorescence channels (DNA fluorescence pseudocoloured magenta, mNG fluorescence pseudocoloured green).

**Figure S3. Null mutant genotyping by diagnostic PCR.**

Diagnostic PCR analysis of gene deletion cell lines. **(A)** Top row, PCR designed to amplify a fragment of the open reading frame (ORF) targeted for knockout. Lane P, amplification from parental genomic DNA (gDNA) as a positive control for the PCR, lane Δ, amplification from the gDNA of the mutant cell line. Asterisk denotes an incomplete knockout, where the targeted ORF remains detectable by diagnostic PCR. Bottom row, amplification of a 191nt fragment of gene IFT88 (LmxM.27.1130) as a quality control for the presence of gDNA in the mutant sample. **(B)** Diagnostic PCR analysis of single and double-gene deletions generated for Figure 3. The label above the lane indicates the amplified ORF; labels underneath the image indicate the gDNA used for each reaction. **(C)** Coverage plots showing Illumina reads mapped to the CARP1 genomic locus. Mutagenised target codons and the silent mutation of the protospacer adjacent motif (PAM) site are indicated.

**Figure S4. Ultrastructure Expansion Microscopy.**

**(A)** Fluorescence micrographs showing flagella of expanded promastigote cells expressing TY::CARP1. Tubulin, stained with TAT-1 is pseudocoloured grey and the anti-TY antibody signal is shown in green. **(B)** Inter-foci distances, from manual measurements in Fiji. Measurements were corrected for the local expansion factor, which was determine using the measured average width of the tubulin signal across each measured flagellum, assuming a real axoneme width of 220 nm. The dashed black line indicates average inter-foci distance of each measured cell, the dotted lines indicate standard deviation.

**Figure S5. Effects of pharmacological and genetic perturbation of PDE activity.**

**(A)** Whole cell cAMP content for *T. brucei* (Tb) bloodstream forms and *L. mexicana* promastigotes (Lmx) treated with 10 µM CpdB or 0.1 % DMSO solvent control for 10 minutes, measured with ELISA. **(B)** Growth curve of TbBSF upon treatment with PDEi (0.1-10 µM CpdB) **(C)** Growth curve of *L. mexicana* promastigotes (LmxPRO) upon treatment with PDEi (0.1-10 µM CpdB). **(D)** Assessment of swimming direction of TbBSF treated with PDEi (0.1-10 µM CpdB) or compounds which elevate cAMP concentrations (100 μM dipyridamole, 250 μM 8-CPT-cAMP, 200 μM sildenafil). Categories were forwards, backwards, switching between forwards-backwards displacement (switch), or no obvious displacement direction (NODD). **(E)** Calculation of the half maximal inhibitory concentration IC50 for CpdB, dipyridamole, 8-CPT-cAMP and sildenafil from MTT based viability assays for TbBSF. Each datapoint is the average of a minimum of 9 technical replicates with error bars indicating one standard deviation. **(F)** Growth curves of the induced TbBSF PDE-B dual knockdown cell line (+ TET) in comparison to a non-induced control (-TET) and the NYsm parental control. **(G)** Growth curves of the *L. mexicana* promastigote Δ*PDE-B1/B2* double-null mutant in comparison to the parental control.

## Supplementary Data

**Supplementary Table 1. Localisation and speed**

A summary table of information comprising the 33 targeted components of the cyclic nucleotide signalling pathway. **(A)** Column A, mutant cell line. Column B, Gene ID. Column C-F, product description, amino acid length, Pfam/Superfamily ID and Pfam/Superfamily Description respectively. Column G-H, localisation descriptors for N- or C-terminally tagged proteins. Abbreviations: CB, cell body. BB, basal body. FL, flagellum. Lys, lysosome. CVC, contractive vacuole complex. Column I, knockout (KO) attempt status categorised as; complete (no detectable copy of the target ORF by diagnostic PCR), incomplete (a detectable copy of the target ORF by diagnostic PCR despite having integrated two drug resistance cassettes), unsuccessful (no mutant survived transfection), not attempted. Column J-L, population swim speed measurements. Where a semi-colons separate numbers, measurements repeated on multiple days. Column M-N, population swim speed average, standard deviation respectively. Column O, p-value derived from unpaired students t-test against parental control speed measurements. Column P-R, population directionality measurements. Where a semi-colons separate number, measurements repeated on multiple days. Column S-T, population directionality average, standard deviation respectively. Column U, p-value derived from unpaired students t-test against parental control directionality measurements. **(B)** The population swim speed measurements from a sub-set of double-null mutants generated. P-values derived from unpaired students t-test against parental control measurements.

**Supplementary Table 2. Oligo Sequences**

**(A)** Manually designed primers for the unique detection of PDE-B1 and PDE-B2 ORFs to validate gene deletions. **(B)** Oligos used for endogenous mutagenesis of the phosphate binding cassette 1 (PBC1) of CARP1 and integration of a drug resistance cassette into the 18S rRNA SSU locus (see Co-CRISPR Methods), **(C)** Primer sequences for amplification of the CARP1 ORF with the addition of two tandem MYC epitopes on the N-terminus for the generation of an episomal addback plasmid (see Methods), and **(D)** Primer sequences for the generation of RNAi target fragments within the *T. brucei* CARP1 and PDE-B ORFs and primers used for qPCR.

**Supplementary Table 3. Antibodies for U-ExM**

Details of primary and secondary antibodies used for the visualization of PDE-B2::myc and TY::CARP1 within promastigote flagella using the U-ExM method. The timing of antibody staining, either pre- or post-gelation, is indicated.

**Supplementary Table 4. Inter-foci distance of TY::CARP1**

Raw inter-foci distance, axoneme width, and expansion factor measurements for TY::CARP1 and TAT1 α-tubulin immunofluorescence signals within promastigote flagella subjected to U-ExM. For each cell, the actual measured inter-foci distance as well as the expansion corrected distances are shown for TY::CARP1 signal. Expansion correction is based on an assumed actual axoneme width of 220 nanometres. Measurements shown for 5 cells with a summary of the average, mode and median of all measurements.

**Supplementary File 1. PBC sequences from proteins co-crystalised with cAMP**

Predicted cyclic nucleotide binding domain (CNBD) sequences obtained from Protein Databank structures co-crystalised with cAMP. Underlined: excluded from sequence logo due to unusual residue insertions within the PBC. Highlighted in bold: proteins which were experimentally co-crystalised with cAMP but where no CNBD was predicted by InterProScan.

**Supplementary File 2. Divergent PBC sequences**

Predicted cyclic nucleotide binding domain (CNBD) sequences harboured within PKAR1 and -R3 orthologues across kinetoplastid species sourced from TritrypDB. CNBDs were predicted using InterProScan.

**Supplementary File 3. Sequence of CARP1 phosphate binding cassette 1 before and after mutagenesis.**

Results from Sanger sequencing of the CARP1 PBC1 locus from the parental cell line (CARP1_CNBD1) and from a clonal cell line generated by co-CRISPR mutagenesis (CARP1_dPBC_cloneF9_SSUi(P)). The translated amino acid sequences are also shown.

## Supplementary Movies

Movie_S1_TbNYsm_1hr_DMSO_50fps_4x_playback.avi

Movie_S2_TbNYsm_1hr_10uMCpdB_50fps_4x_playback.avi

Movie_S3_TbNYsm_5hr_DMSO_50fps_4x_playback.avi

Movie_S4_TbNYsm_5hr_10uMCpdB_50fps_4x_playback.avi

Movie_S5_TbNYsm_8hr_DMSO_50fps_4x_playback.avi

Movie_S6_TbNYsm_8hr_10uMCpdB_50fps_4x_playback.avi

Movie_S7_PDEB_noTET_14hr_50fps_4x_playback.avi

Movie_S8_PDEB_TET_14hr_50fps_4x_playback.avi

Movie_S9_PDEB_noTET_24hr_50fps_4x_playback.avi

Movie_S10_PDEB_TET_24hr_50fps_4x_playback.avi

Movie_S11_CARP1_noTET_DMSO_50fps_4x_playback.avi

Movie_S12_CARP1_noTET_10uMCpdB_50fps_4x_playback.avi

Movie_S13_CARP1_TETday5_DMSO_50fps_4x_playback.avi

Movie_S14_CARP1_TETday5_10uMCpdB_50fps_4x_playback.avi

## References

Altschul, S.F., W. Gish, W. Miller, E.W. Myers, and D.J. Lipman. 1990. Basic local alignment search tool. J Mol Biol. 215:403–410.

Amack, J.D. 2022. Structures and functions of cilia during vertebrate embryo development. Molecular Reproduction and Development. 89:579–596.

Ayoub, S., N.D.R. Rivera Sanchez, J. Fischoeder, M. Balbach, L.R. Levin, J. Buck, and C. Ritagliati. 2025. Cyclic AMP Rescue of Motility in Sperm Devoid of Soluble Adenylyl Cyclase. Int J Mol Sci. 26.

Bachmaier, S., G. Giacomelli, E. Calvo-Alvarez, L.R. Vieira, J. Van Den Abbeele, A. Aristodemou, E. Lorentzen, M.K. Gould, A. Brennand, J.W. Dupuy, I. Forne, A. Imhof, M. Bramkamp, D. Salmon, B. Rotureau, and M. Boshart. 2022. A multi-adenylate cyclase regulator at the flagellar tip controls African trypanosome transmission. Nat Commun. 13:5445.

Bachmaier, S., M.K. Gould, E. Polatoglou, R. Omelianczyk, A.E. Brennand, M.A. Aloraini, J.C. Munday, D. Horn, M. Boshart, and H.P. de Koning. 2023. Novel kinetoplastid-specific cAMP binding proteins identified by RNAi screening for cAMP resistance in Trypanosoma brucei. Frontiers in Cellular and Infection Microbiology. 13:1204707.

Bachmaier, S., Y. Volpato Santos, S. Kramer, G.B. Githure, T. Klockner, J. Pepperl, C. Baums, R. Schenk, F. Schwede, H.G. Genieser, J.W. Dupuy, I. Forne, A. Imhof, J. Basquin, E. Lorentzen, and M. Boshart. 2019. Nucleoside analogue activators of cyclic AMP-independent protein kinase A of Trypanosoma. Nat Commun. 10:1421.

Bargul, J.L., J. Jung, F.A. McOdimba, C.O. Omogo, V.O. Adung’a, T. Kruger, D.K. Masiga, and M. Engstler. 2016. Species-Specific Adaptations of Trypanosome Morphology and Motility to the Mammalian Host. PLoS pathogens. 12:e1005448.

Baron, D.M., Z.P. Kabututu, and K.L. Hill. 2007. Stuck in reverse: loss of LC1 in Trypanosoma brucei disrupts outer dynein arms and leads to reverse flagellar beat and backward movement. Journal of Cell Science. 120:1513–1520.

Bazan, R., A. Schrofel, E. Joachimiak, M. Poprzeczko, G. Pigino, and D. Wloga. 2021. Ccdc113/Ccdc96 complex, a novel regulator of ciliary beating that connects radial spoke 3 to dynein g and the nexin link. PLoS Genetics. 17:e1009388.

Beneke, T., F. Demay, E. Hookway, N. Ashman, H. Jeffery, J. Smith, J. Valli, T. Becvar, J. Myskova, T. Lestinova, S. Shafiq, J. Sadlova, P. Volf, R.J. Wheeler, and E. Gluenz. 2019. Genetic dissection of a *Leishmania* flagellar proteome demonstrates requirement for directional motility in sand fly infections. PLoS Pathogens. 15:e1007828.

Beneke, T., and E. Gluenz. 2019. LeishGEdit: A Method for Rapid Gene Knockout and Tagging Using CRISPR-Cas9. Methods Mol Biol. 1971:189–210.

Beneke, T., R. Madden, L. Makin, J. Valli, J. Sunter, and E. Gluenz. 2017. A CRISPR Cas9 high-throughput genome editing toolkit for kinetoplastids. Royal Society Open Science. 4:170095.

Berman, H.M., L.F. Ten Eyck, D.S. Goodsell, N.M. Haste, A. Kornev, and S.S. Taylor. 2005. The cAMP binding domain: an ancient signaling module. Proceedings of the National Academy of Sciences of the United States of America. 102:45–50.

Bochud-Allemann, N., and A. Schneider. 2002. Mitochondrial substrate level phosphorylation is essential for growth of procyclic Trypanosoma brucei. The Journal of Biological Chemistry. 277:32849–32854.

Bock, A., R. Irannejad, and J.D. Scott. 2024. cAMP signaling: a remarkably regional affair. Trends Biochem Sci. 49:305–317.

Bolhassani, A., T. Taheri, Y. Taslimi, S. Zamanilui, F. Zahedifard, N. Seyed, F. Torkashvand, B. Vaziri, and S. Rafati. 2011. Fluorescent Leishmania species: development of stable GFP expression and its application for in vitro and in vivo studies. Experimental Parasitology. 127:637–645.

Branche, C., L. Kohl, G. Toutirais, J. Buisson, J. Cosson, and P. Bastin. 2006. Conserved and specific functions of axoneme components in trypanosome motility. Journal of Cell Science. 119:3443–3455.

Broadhead, R., H.R. Dawe, H. Farr, S. Griffiths, S.R. Hart, N. Portman, M.K. Shaw, M.L. Ginger, S.J. Gaskell, P.G. McKean, and K. Gull. 2006. Flagellar motility is required for the viability of the bloodstream trypanosome. Nature. 440:224–227.

Brokaw, C.J. 1965. Non-sinusoidal bending waves of sperm flagella. J Exp Biol. 43:155–169.

Brokaw, C.J. 1979. Calcium-induced asymmetrical beating of triton-demembranated sea urchin sperm flagella. The Journal of Cell Biology. 82:401–411.

Brokaw, C.J. 1987. Regulation of sperm flagellar motility by calcium and cAMP-dependent phosphorylation. J Cell Biochem. 35:175–184.

Brown, J.M., C. Hardin, and J. Gaertig. 1999. Rotokinesis, a novel phenomenon of cell locomotion-assisted cytokinesis in the ciliate Tetrahymena thermophila. Cell Biol Int. 23:841–848.

Chen, Y.S., G. Kozlov, R. Fakih, Y. Funato, H. Miki, and K. Gehring. 2018. The cyclic nucleotide-binding homology domain of the integral membrane protein CNNM mediates dimerization and is required for Mg(2+) efflux activity. The Journal of Biological Chemistry. 293:19998–20007.

Consortium, w. 2019. Protein Data Bank: the single global archive for 3D macromolecular structure data. Nucleic Acids Research. 47:D520–D528.

Crooks, G.E., G. Hon, J.M. Chandonia, and S.E. Brenner. 2004. WebLogo: a sequence logo generator. Genome research. 14:1188–1190.

de Koning, H.P., M.K. Gould, G.J. Sterk, H. Tenor, S. Kunz, E. Luginbuehl, and T. Seebeck. 2012. Pharmacological validation of Trypanosoma brucei phosphodiesterases as novel drug targets. The Journal of Infectious Diseases. 206:229–237.

Edwards, B.F.L., R.J. Wheeler, A.R. Barker, F.F. Moreira-Leite, K. Gull, and J.D. Sunter. 2018. Direction of flagellum beat propagation is controlled by proximal/distal outer dynein arm asymmetry. Proceedings of the National Academy of Sciences of the United States of America. 115:E7341–E7350.

El-Gebali, S., J. Mistry, A. Bateman, S.R. Eddy, A. Luciani, S.C. Potter, M. Qureshi, L.J. Richardson, G.A. Salazar, A. Smart, E.L.L. Sonnhammer, L. Hirsh, L. Paladin, D. Piovesan, S.C.E. Tosatto, and R.D. Finn. 2019. The Pfam protein families database in 2019. Nucleic Acids Research. 47:D427–D432.

Engstler, M., T. Pfohl, S. Herminghaus, M. Boshart, G. Wiegertjes, N. Heddergott, and P. Overath. 2007. Hydrodynamic flow-mediated protein sorting on the cell surface of trypanosomes. Cell. 131:505–515.

Fochler, S., M.H. Doran, T. Beneke, J. Smith, C. Fort, B.J. Walker, A. Brown, E. Gluenz, and R.J. Wheeler. 2025. Axonemal dynein contributions to flagellar beat types and waveforms. bioRxiv.

Fochler, S., B.J. Walker, R.J. Wheeler, and E. Gluenz. 2026. Divergent protein kinase A contributes to the regulation of flagellar waveforms in Leishmania mexicana. Journal of Cell Science. 139.

Fort, C., B.J. Walker, L. Baert, and R.J. Wheeler. 2025. Proteins with proximal-distal asymmetries in axoneme localisation control flagellum beat frequency. Nat Commun. 16:3237.

Gabriel, H.B., R. Kelly, F. Moreira-Leite, and J.D. Sunter. 2024. Dramatic reduction in trypanosome motility occurs without large-scale changes to paraflagellar rod ultrastructure. bioRxiv. 2024.04.19.590284.

Gadelha, C., B. Wickstead, and K. Gull. 2007. Flagellar and ciliary beating in trypanosome motility. Cell Motility and the Cytoskeleton. 64:629–643.

Gadelha, C., B. Wickstead, P.G. McKean, and K. Gull. 2006. Basal body and flagellum mutants reveal a rotational constraint of the central pair microtubules in the axonemes of trypanosomes. Journal of Cell Science. 119:2405–2413.

Gambarotto, D., V. Hamel, and P. Guichard. 2021. Ultrastructure expansion microscopy (U-ExM). Methods in Cell Biology. 161:57–81.

Ginger, M.L., N. Portman, and P.G. McKean. 2008. Swimming with protists: perception, motility and flagellum assembly. Nat Rev Microbiol. 6:838–850.

Gould, M.K., S. Bachmaier, J.A. Ali, S. Alsford, D.N. Tagoe, J.C. Munday, A.C. Schnaufer, D. Horn, M. Boshart, and H.P. de Koning. 2013. Cyclic AMP effectors in African trypanosomes revealed by genome-scale RNA interference library screening for resistance to the phosphodiesterase inhibitor CpdA. Antimicrobial Agents and Chemotherapy. 57:4882–4893.

Hardin, W.R., R. Li, J. Xu, A.M. Shelton, G.C.M. Alas, V.N. Minin, and A.R. Paredez. 2017. Myosin-independent cytokinesis in Giardia utilizes flagella to coordinate force generation and direct membrane trafficking. Proceedings of the National Academy of Sciences of the United States of America. 114:E5854–E5863.

Heddergott, N., T. Kruger, S.B. Babu, A. Wei, E. Stellamanns, S. Uppaluri, T. Pfohl, H. Stark, and M. Engstler. 2012. Trypanosome motion represents an adaptation to the crowded environment of the vertebrate bloodstream. PLoS Pathogens. 8:e1003023.

Hendrickson, T.W., C.A. Perrone, P. Griffin, K. Wuichet, J. Mueller, P. Yang, M.E. Porter, and W.S. Sale. 2004. IC138 is a WD-repeat dynein intermediate chain required for light chain assembly and regulation of flagellar bending. Molecular Biology of the Cell. 15:5431–5442.

Hirumi, H., and K. Hirumi. 1989. Continuous cultivation of Trypanosoma brucei blood stream forms in a medium containing a low concentration of serum protein without feeder cell layers. The Journal of Parasitology. 75:985–989.

Imhof, S., J. Zhang, H. Wang, K.H. Bui, H. Nguyen, I. Atanasov, W.H. Hui, S.K. Yang, Z.H. Zhou, and K.L. Hill. 2019. Cryo electron tomography with volta phase plate reveals novel structural foundations of the 96-nm axonemal repeat in the pathogen Trypanosoma brucei. eLife. 8.

Jager, A.V., J.G. De Gaudenzi, J.G. Mild, B. Mc Cormack, S. Pantano, D.L. Altschuler, and M.M. Edreira. 2014. Identification of novel cyclic nucleotide binding proteins in Trypanosoma cruzi. Molecular and Biochemical Parasitology. 198:104–112.

Kendall, O., O.T. Hoang, J.L. Wort, H. Hamzeh, H.G. Korschen, R. Pascal, K. Korsching, M. Wu-Lu, W. Bonigk, C. Kambach, L. Alvarez, R. Seifert, T. Strunker, M.A. Mroginski, and U.B. Kaupp. 2026. Soluble adenylyl cyclase in nonmammalian sperm is directly controlled by pH, not by HCO(3)(-) or Ca(2). Proceedings of the National Academy of Sciences of the United States of America. 123:e2505026123.

King, S.M., and R.S. Patel-King. 1995. Identification of a Ca(2+)-binding light chain within Chlamydomonas outer arm dynein. Journal of Cell Science. 108 ( Pt 12):3757–3764.

Kinukawa, M., S. Oda, Y. Shirakura, M. Okabe, J. Ohmuro, S.A. Baba, M. Nagata, and F. Aoki. 2006. Roles of cAMP in regulating microtubule sliding and flagellar bending in demembranated hamster spermatozoa. FEBS Letters. 580:1515–1520.

Leung, M.R., C. Sun, J. Zeng, J.R. Anderson, Q. Niu, W. Huang, W.E.M. Noteborn, A. Brown, T. Zeev-Ben-Mordehai, and R. Zhang. 2025. Structural diversity of axonemes across mammalian motile cilia. Nature. 637:1170–1177.

Marques, C.A., M. Ridgway, M. Tinti, A. Cassidy, and D. Horn. 2022. Genome-scale RNA interference profiling of Trypanosoma brucei cell cycle progression defects. Nat Commun. 13:5326.

Meng, E.C., T.D. Goddard, E.F. Pettersen, G.S. Couch, Z.J. Pearson, J.H. Morris, and T.E. Ferrin. 2023. UCSF ChimeraX: Tools for structure building and analysis. Protein science : a publication of the Protein Society. 32:e4792.

Mizuno, K., K. Shiba, M. Okai, Y. Takahashi, Y. Shitaka, K. Oiwa, M. Tanokura, and K. Inaba. 2012. Calaxin drives sperm chemotaxis by Ca(2)(+)-mediated direct modulation of a dynein motor. Proceedings of the National Academy of Sciences of the United States of America. 109:20497–20502.

Mukhopadhyay, A.G., and C.S. Dey. 2016. Reactivation of flagellar motility in demembranated Leishmania reveals role of cAMP in flagellar wave reversal to ciliary waveform. Scientific Reports. 6:37308.

Ober, V.T., G.B. Githure, Y. Volpato Santos, S. Becker, G. Moya Munoz, J. Basquin, F. Schwede, E. Lorentzen, and M. Boshart. 2024. Purine nucleosides replace cAMP in allosteric regulation of PKA in trypanosomatid pathogens. eLife. 12.

Oberholzer, M., G. Langousis, H.T. Nguyen, E.A. Saada, M.M. Shimogawa, Z.O. Jonsson, S.M. Nguyen, J.A. Wohlschlegel, and K.L. Hill. 2011. Independent analysis of the flagellum surface and matrix proteomes provides insight into flagellum signaling in mammalian-infectious Trypanosoma brucei. Mol Cell Proteomics. 10:M111 010538.

Oberholzer, M., G. Marti, M. Baresic, S. Kunz, A. Hemphill, and T. Seebeck. 2007. The Trypanosoma brucei cAMP phosphodiesterases TbrPDEB1 and TbrPDEB2: flagellar enzymes that are essential for parasite virulence. The FASEB journal : official publication of the Federation of American Societies for Experimental Biology. 21:720–731.

Oberholzer, M., E.A. Saada, and K.L. Hill. 2015. Cyclic AMP Regulates Social Behavior in African Trypanosomes. mBio. 6:e01954–01914.

Pandurangan, A.P., J. Stahlhacke, M.E. Oates, B. Smithers, and J. Gough. 2019. The SUPERFAMILY 2.0 database: a significant proteome update and a new webserver. Nucleic acids research. 47:D490–D494.

Paysan-Lafosse, T., M. Blum, S. Chuguransky, T. Grego, B.L. Pinto, G.A. Salazar, M.L. Bileschi, P. Bork, A. Bridge, L. Colwell, J. Gough, D.H. Haft, I. Letunic, A. Marchler-Bauer, H. Mi, D.A. Natale, C.A. Orengo, A.P. Pandurangan, C. Rivoire, C.J.A. Sigrist, I. Sillitoe, N. Thanki, P.D. Thomas, S.C.E. Tosatto, C.H. Wu, and A. Bateman. 2023. InterPro in 2022. Nucleic Acids Research. 51:D418–D427.

Peng, D., and R. Tarleton. 2015. EuPaGDT: a web tool tailored to design CRISPR guide RNAs for eukaryotic pathogens. Microbial genomics. 1:e000033.

Ralston, K.S., and K.L. Hill. 2006. Trypanin, a component of the flagellar Dynein regulatory complex, is essential in bloodstream form African trypanosomes. PLoS Pathogens. 2:e101.

Ralston, K.S., A.G. Lerner, D.R. Diener, and K.L. Hill. 2006. Flagellar motility contributes to cytokinesis in Trypanosoma brucei and is modulated by an evolutionarily conserved dynein regulatory system. Eukaryotic Cell. 5:696–711.

Salmon, D. 2018. Adenylate Cyclases of Trypanosoma brucei, Environmental Sensors and Controllers of Host Innate Immune Response. Pathogens. 7.

Satir, P. 1968. Studies on cilia. 3. Further studies on the cilium tip and a "sliding filament" model of ciliary motility. The Journal of cell biology. 39:77–94.

Satir, P., T. Heuser, and W.S. Sale. 2014. A Structural Basis for How Motile Cilia Beat. Bioscience. 64:1073–1083.

Schindelin, J., I. Arganda-Carreras, E. Frise, V. Kaynig, M. Longair, T. Pietzsch, S. Preibisch, C. Rueden, S. Saalfeld, B. Schmid, J.Y. Tinevez, D.J. White, V. Hartenstein, K. Eliceiri, P. Tomancak, and A. Cardona. 2012. Fiji: an open-source platform for biological-image analysis. Nature Methods. 9:676–682.

Shanmugasundram, A., D. Starns, U. Bohme, B. Amos, P.A. Wilkinson, O.S. Harb, S. Warrenfeltz, J.C. Kissinger, M.A. McDowell, D.S. Roos, K. Crouch, and A.R. Jones. 2023. TriTrypDB: An integrated functional genomics resource for kinetoplastida. PLoS Negl Trop Dis. 17:e0011058.

Shaw, S., S.F. DeMarco, R. Rehmann, T. Wenzler, F. Florini, I. Roditi, and K.L. Hill. 2019. Flagellar cAMP signaling controls trypanosome progression through host tissues. Nat Commun. 10:803.

Shiba, K., S.A. Baba, T. Inoue, and M. Yoshida. 2008. Ca2+ bursts occur around a local minimal concentration of attractant and trigger sperm chemotactic response. Proceedings of the National Academy of Sciences of the United States of America. 105:19312–19317.

Shimogawa, M.M., S.S. Ray, N. Kisalu, Y. Zhang, Q. Geng, A. Ozcan, and K.L. Hill. 2018. Parasite motility is critical for virulence of African trypanosomes. Scientific Reports. 8:9122.

Stival, C., C. Ritagliati, X. Xu, M.G. Gervasi, G.M. Luque, C. Baro Graf, J.L. De la Vega-Beltran, N. Torres, A. Darszon, D. Krapf, M.G. Buffone, P.E. Visconti, and D. Krapf. 2018. Disruption of protein kinase A localization induces acrosomal exocytosis in capacitated mouse sperm. The Journal of Biological Chemistry. 293:9435–9447.

Sunter, J.D., and K. Gull. 2016. The Flagellum Attachment Zone: ‘The Cellular Ruler’ of Trypanosome Morphology. Trends in parasitology. 32:309–324.

Walker, B.J., K. Ishimoto, and R.J. Wheeler. 2019. Automated identification of flagella from videomicroscopy via the medial axis transform. Scientific Reports. 9:5015.

Walker, B.J., and R.J. Wheeler. 2019. High-speed multifocal plane fluorescence microscopy for three-dimensional visualisation of beating flagella. Journal of cell science. 132.

Wallmeier, J., K.G. Nielsen, C.E. Kuehni, J.S. Lucas, M.W. Leigh, M.A. Zariwala, and H. Omran. 2020. Motile ciliopathies. Nat Rev Dis Primers. 6:77.

Walton, T., M. Gui, S. Velkova, M.R. Fassad, R.A. Hirst, E. Haarman, C. O’Callaghan, M. Bottier, T. Burgoyne, H.M. Mitchison, and A. Brown. 2023. Axonemal structures reveal mechanoregulatory and disease mechanisms. Nature. 618:625–633.

Wan, K.Y., and G. Jekely. 2021. Origins of eukaryotic excitability. Philosophical transactions of the Royal Society of London. Series B, Biological Sciences. 376:20190758.

Wang, Z., T. Beneke, E. Gluenz, and R.J. Wheeler. 2020. The single flagellum of Leishmania has a fixed polarisation of its asymmetric beat. Journal of cell science. 133.

Wheeler, R.J. 2017. Use of chiral cell shape to ensure highly directional swimming in trypanosomes. PLoS Computational Biology. 13:e1005353.

Wirtz, E., S. Leal, C. Ochatt, and G.A. Cross. 1999. A tightly regulated inducible expression system for conditional gene knock-outs and dominant-negative genetics in Trypanosoma brucei. Molecular and biochemical parasitology. 99:89–101.

Wloga, D., E. Joachimiak, A. Osinka, S. Ahmadi, and S. Majhi. 2024. Motile Cilia in Female and Male Reproductive Tracts and Fertility. Cells. 13.

Xia, X., M.M. Shimogawa, H. Wang, S. Liu, A. Wijono, G. Langousis, A.M. Kassem, J.A. Wohlschlegel, K.L. Hill, and Z.H. Zhou. 2025. Trypanosome doublet microtubule structures reveal flagellum assembly and motility mechanisms. Science. 387:eadr3314.

Zhang, X., H. Hu, Z.R. Lun, and Z. Li. 2019. Functional analyses of an axonemal inner-arm dynein complex in the bloodstream form of Trypanosoma brucei uncover its essential role in cytokinesis initiation. Molecular Microbiology. 112:1718–1730.

Zoraghi, R., and T. Seebeck. 2002. The cAMP-specific phosphodiesterase TbPDE2C is an essential enzyme in bloodstream form Trypanosoma brucei. Proceedings of the National Academy of Sciences of the United States of America. 99:4343–4348.

