## Supplementary Figures for "Towards a mechanism of cyclic AMP-dependent waveform switching in a motile flagellum"

Fochler *et al*., 2026

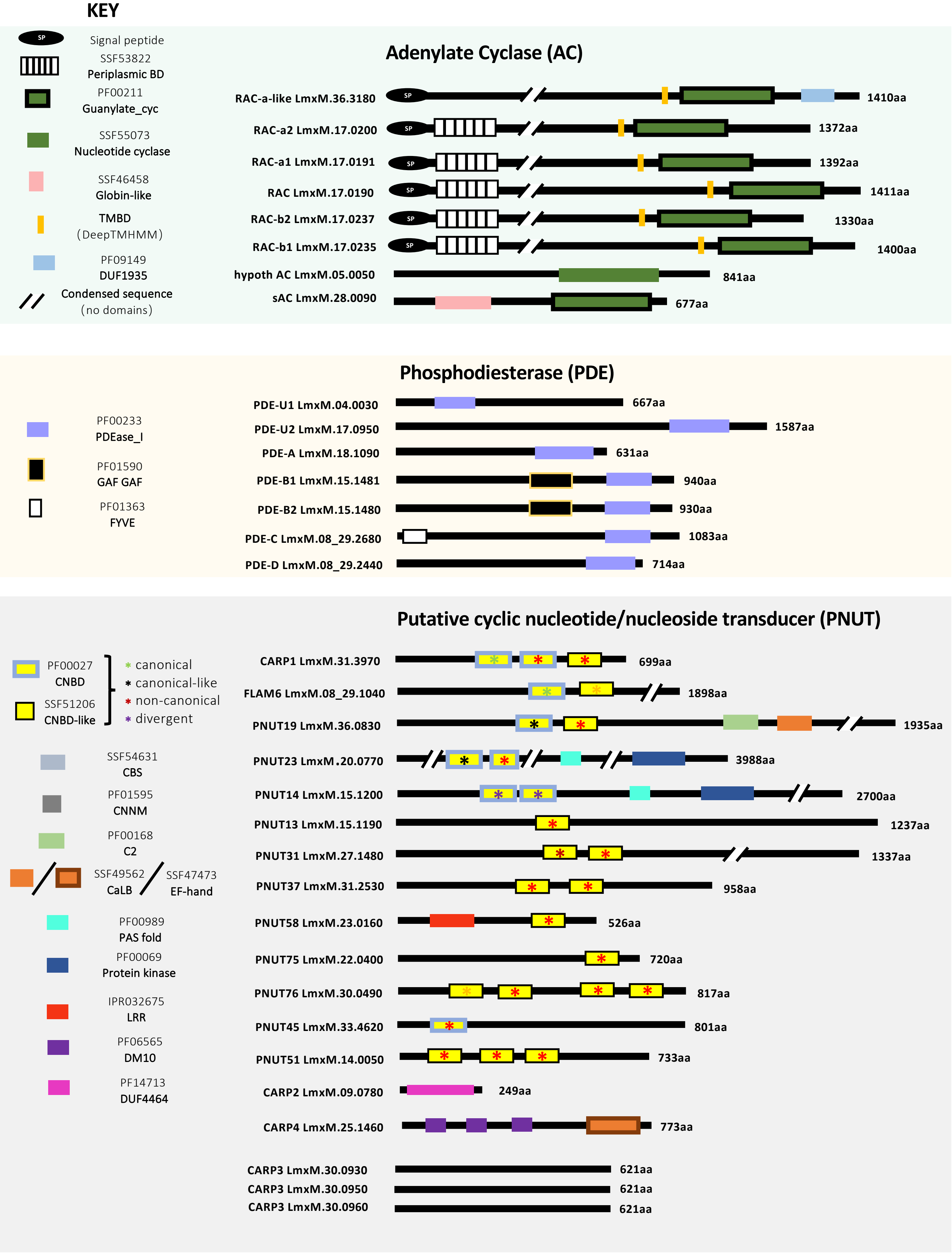


**Supplementary Figure 1A**

| | | PBC / dPBC |
|---|---|---|
| **ref** | ***B. taurus*_PKAR I-α** | G E L A L I Y G T P R A A |
| | FLAM6_LmxM.08_29.1040_1 | G E L S V L F H E P R H C |
| | CARP1_LmxM.31.3970_1 | G E F A L V C K E P R S A |
| | PNUT19_LmxM.36.0830_1 | G E E S V L F H D R R N C |
| | PNUT23_LmxM.20.0770_1 | G E M E M S Y D V E R S R |
| **ref** | ***L. mexicana*_PKAR1_1** | G E L E L L Y D T P A V A |
| | PNUT14_LmxM.15.1200_1 | G E L E L M Y K Q A M C A |
| | PNUT14_LmxM.15.1200_2 | G E L E F L F N H L T V A |
| | PNUT19_LmxM.36.0830_2 | G E L C L K P H L - W P Y |
| | FLAM6_LmxM.08_29.1040_2 | G E G C L I P H R W P L G |
| | CARP1_LmxM.31.3970_2 | G E R I A L M G K T L N V |
| | PNUT13_LmxM.15.1190_1 | G E L I L D F G A P V Q H |
| | PNUT37_LmxM.31.2530_1 | G E T S C I F G D S V G D |
| | PNUT76_LmxM.30.0490_3 | G E I T V V N S D T G E A |
| | PNUT37_LmxM.31.2530_2 | N R L L L F F E G R A G I |
| | PNUT76_LmxM.30.0490_1 | G G S A L F A G T Y R A L |
| | PNUT76_LmxM.30.0490_2 | G S V A L M H V Q R G G G |
| | CARP1_LmxM.31.3970_3 | S T P T V F L N G E R I A |
| | PNUT31_LmxM.27.1480_1 | G G S A L F A G T Y R A L |
| | PNUT58_LmxM.23.0160 | G I E A L V S R K R Q S S |
| | PNUT23_LmxM.20.0770_2 | G N V R M T Y Q T P P S S |
| | PNUT31_LmxM.27.1480_1 | G G S A L F A G T Y R A L |
| | PNUT75_LmxM.22.0400 | G D L A Y L N E D P D H V |
| | PNUT76_LmxM.30.0490_4 | G R I G A Y V R G R A A D |

- canonical
- canonical-like
- divergent
- non-canonical

### Supplementary Figure 1B

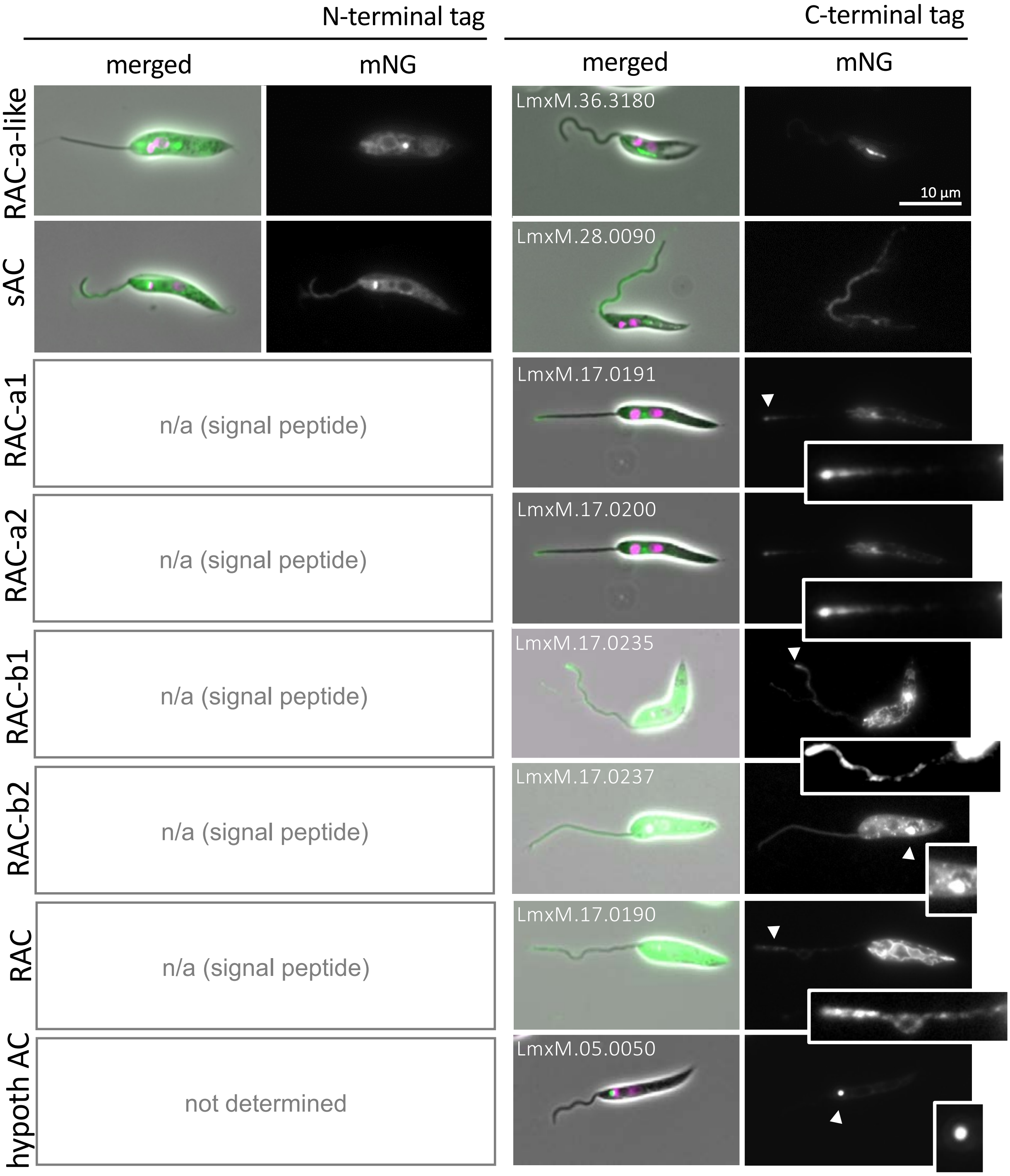


**Supplementary Figure 2A**

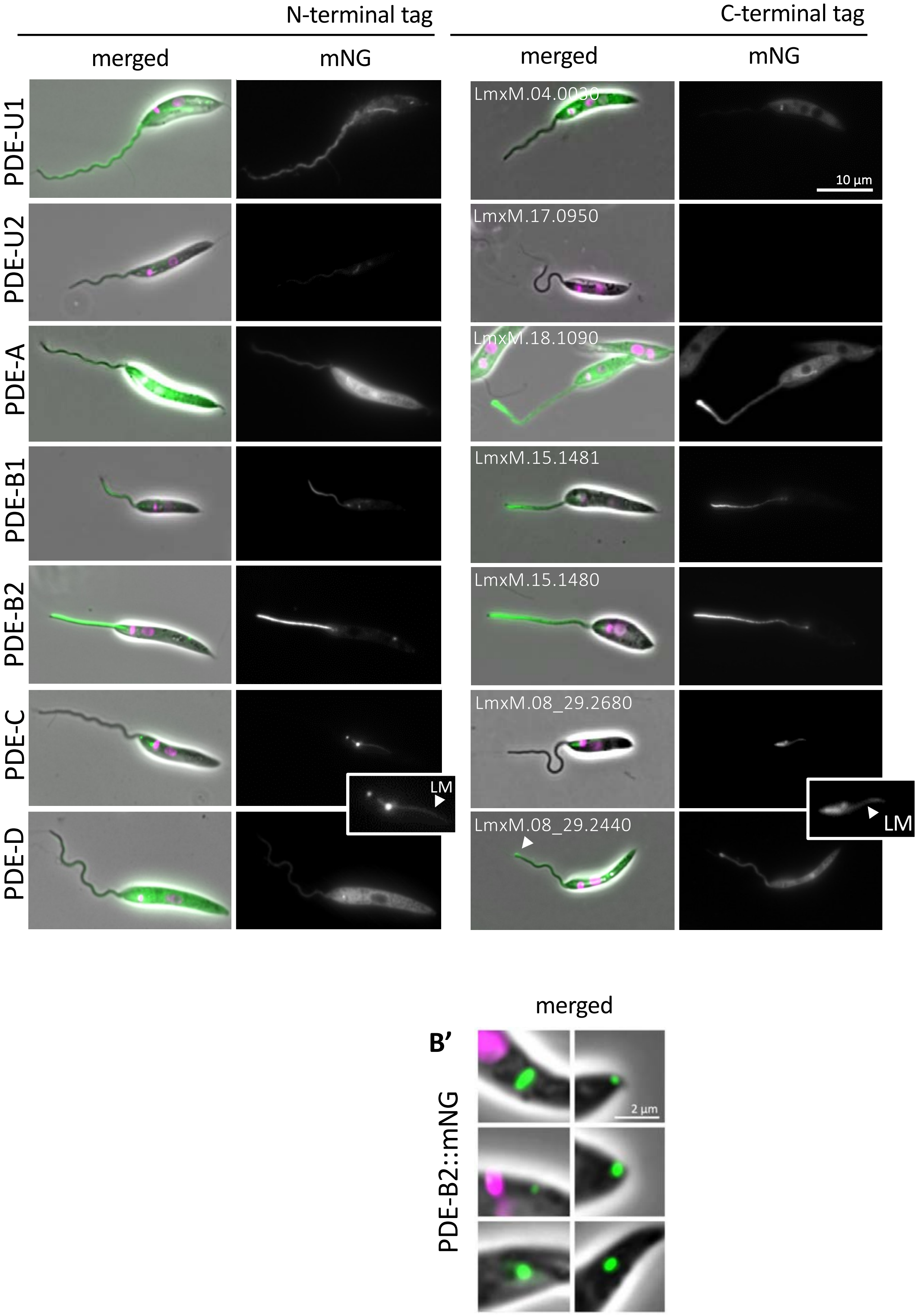


**Supplementary Figure 2B**

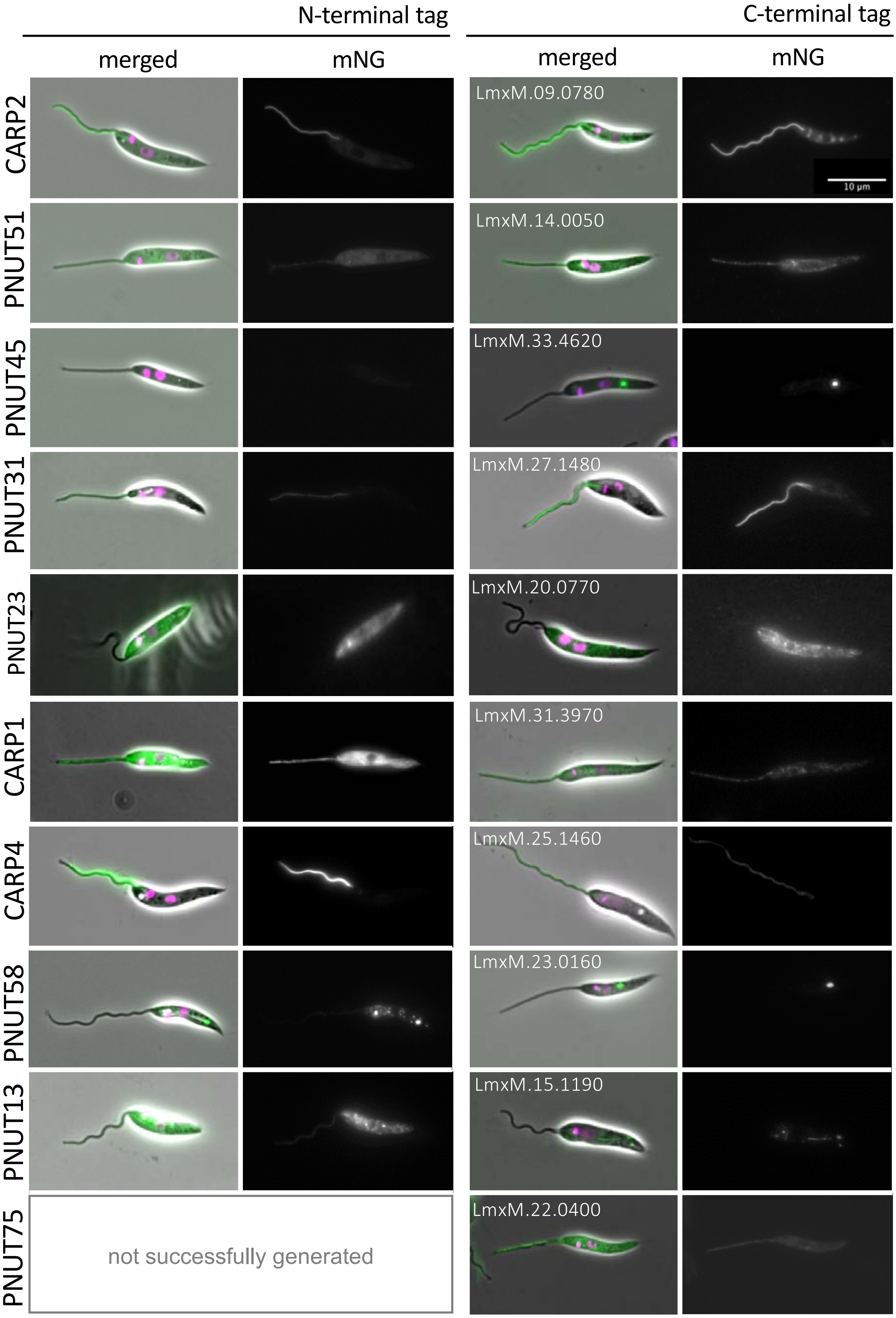


**(SFig 2C – continued on next page)**

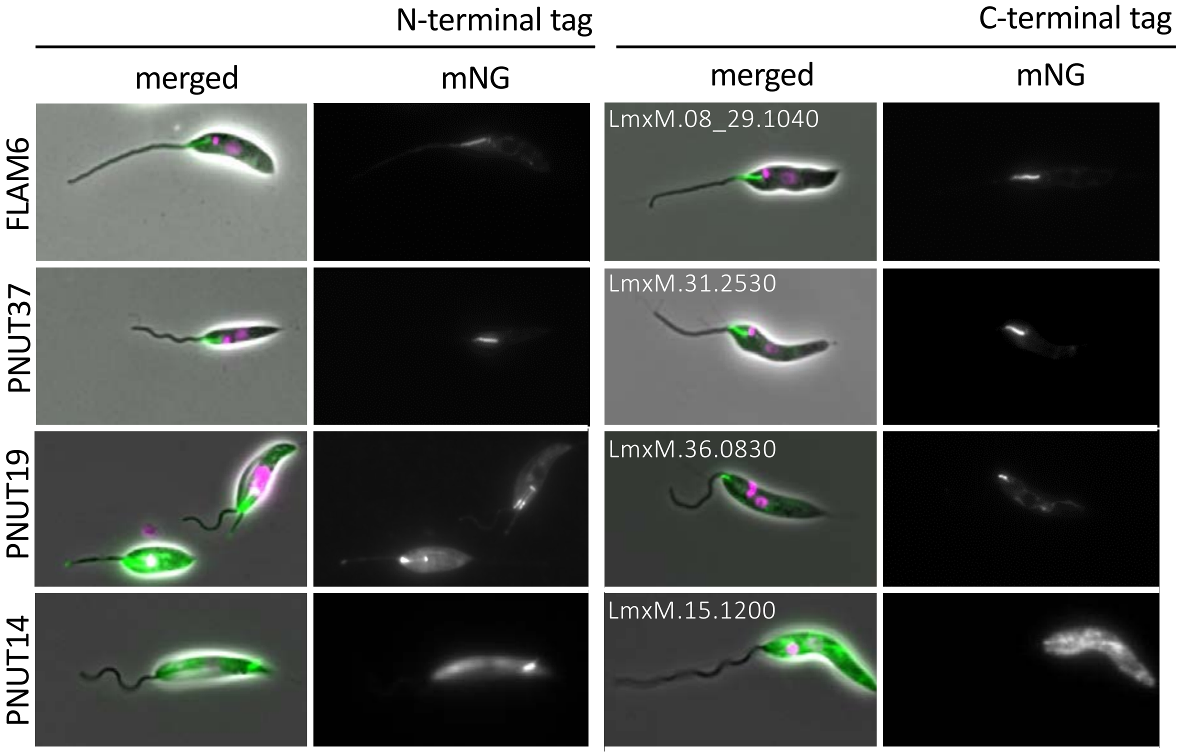


**Supplementary Figure 2C**

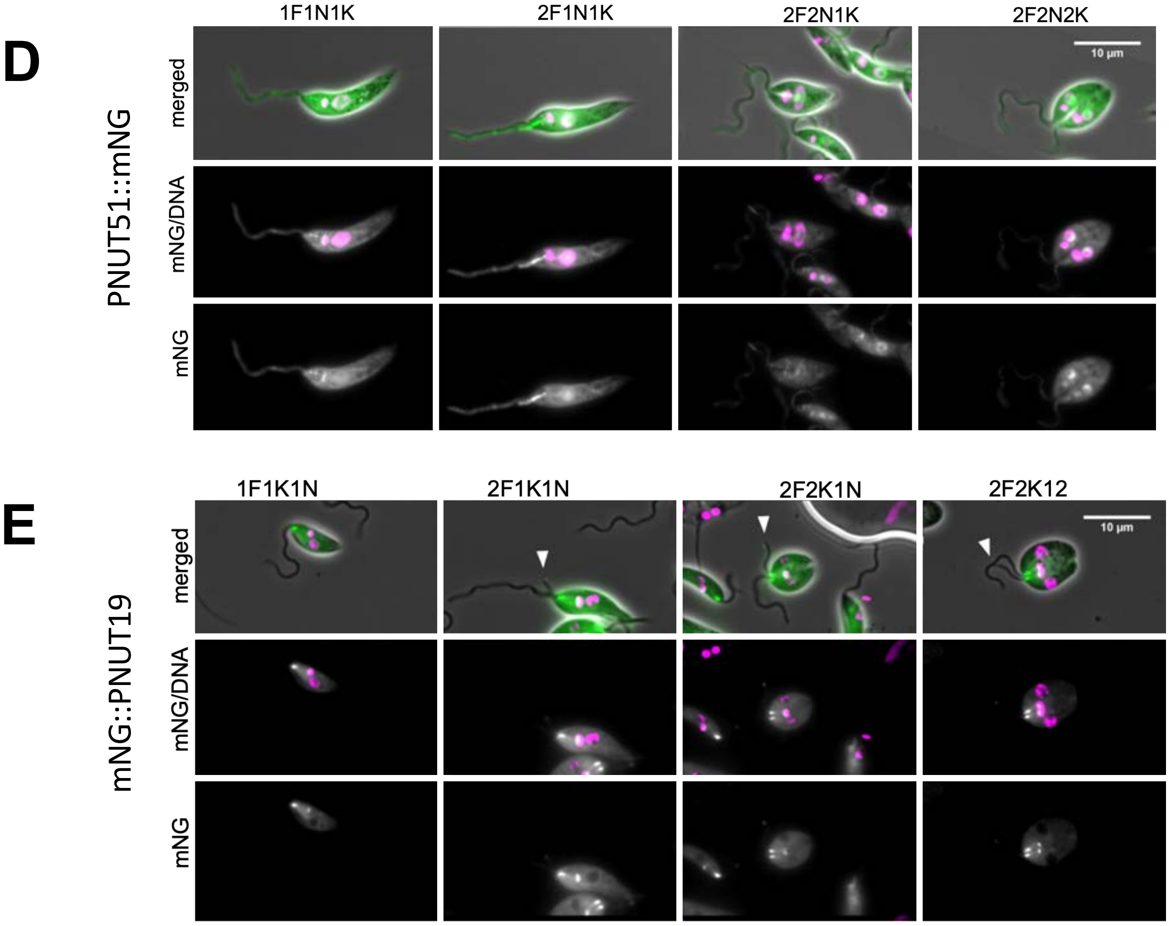


**Supplementary Figure 2**

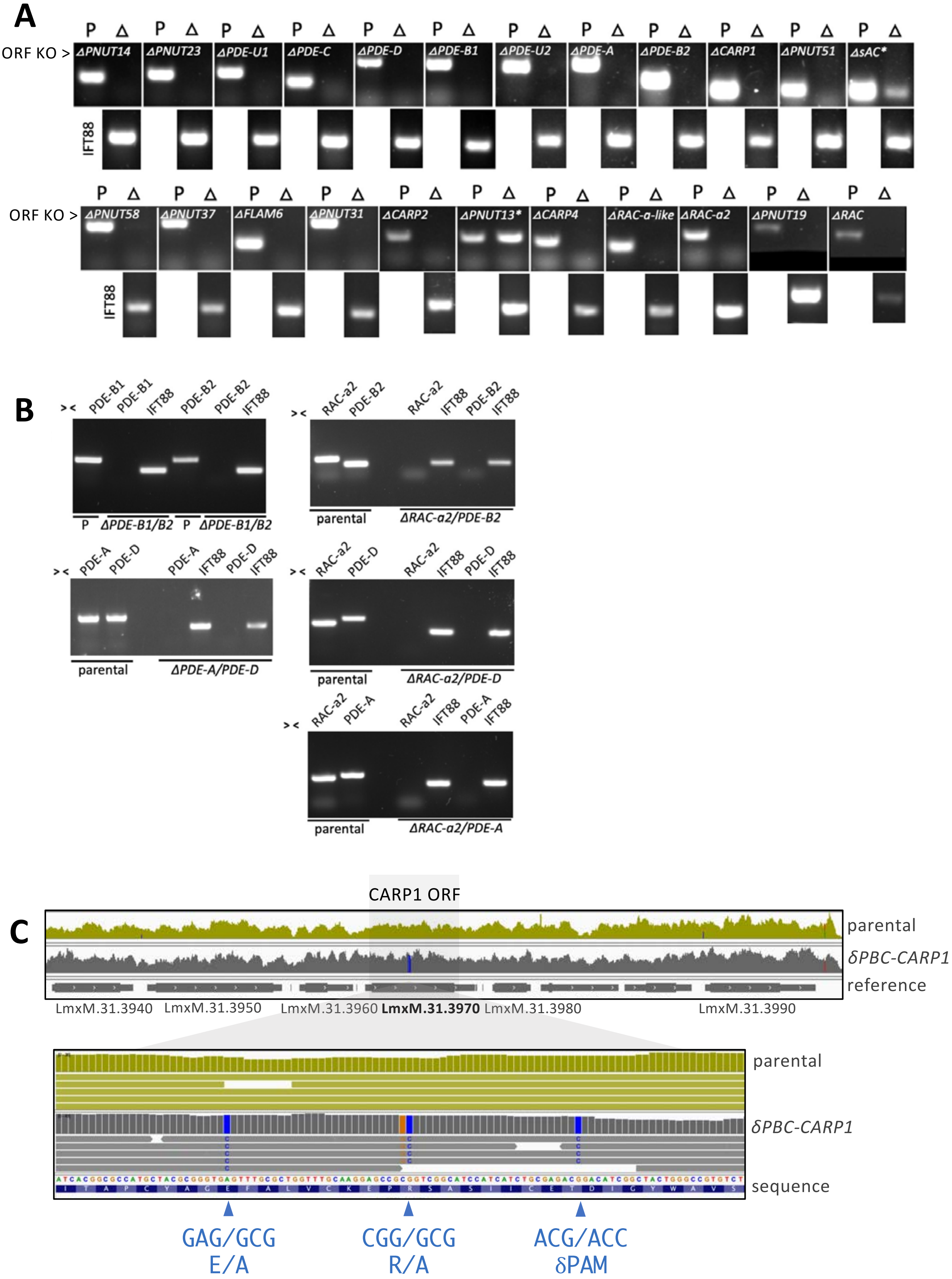



### Supplementary Figure 3

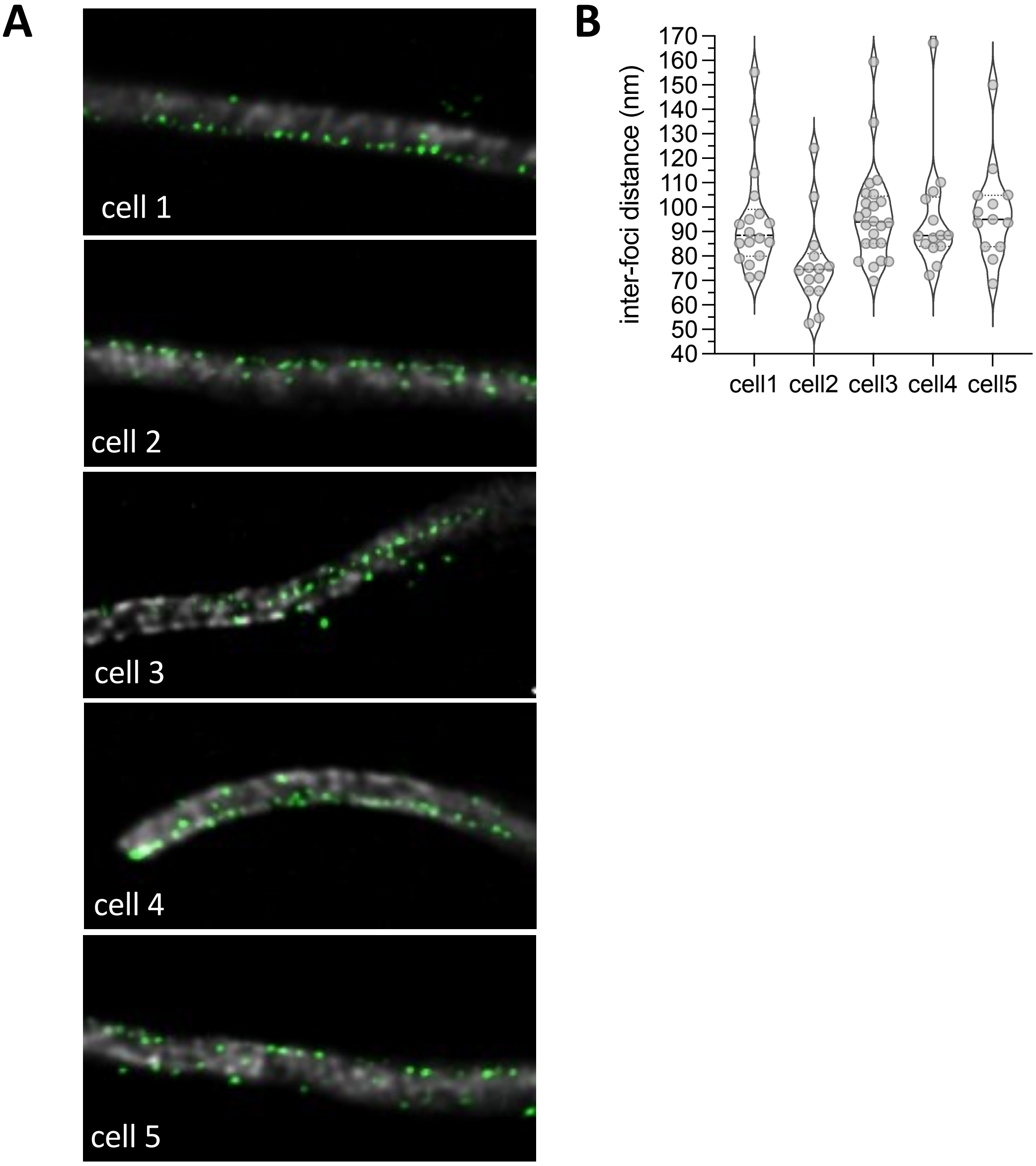


### Supplementary Figure 4

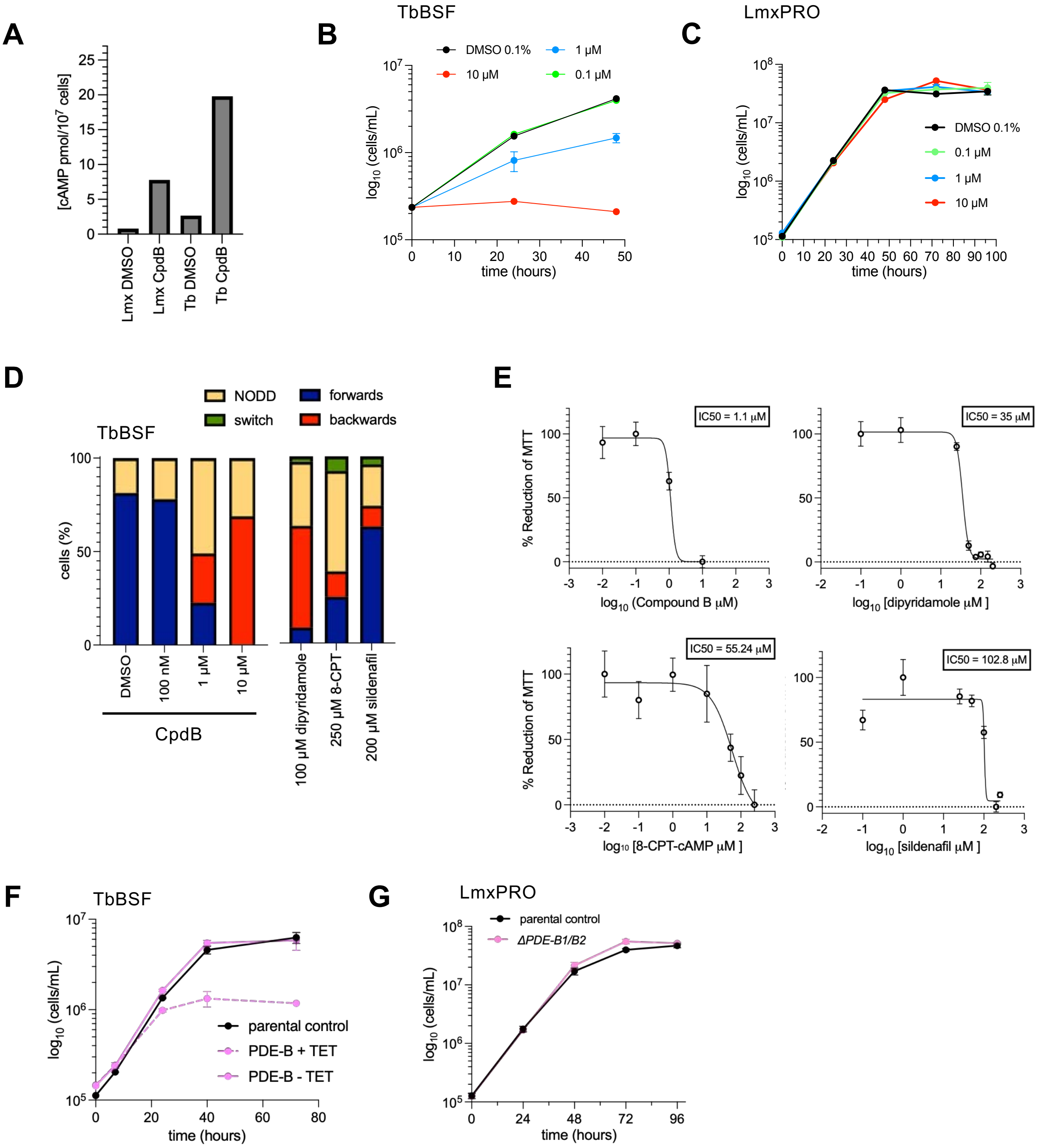


### Supplementary Figure 5
